# The Batten disease protein CLN7/MFSD8 is a lysosomal lysophosphatidylglycerol transporter for the BMP pathway

**DOI:** 10.64898/2026.11.30.765113

**Authors:** Hisham N. Alsohybe, Ibrahim B. Maaz, Ali Ghoochani, Isabelle V. Peña, Chetan R. Chilkunda, Matthew J. Matrongolo, Daniel Saarela, Eshaan S. Rawat, Shadler Nguyen, Stefania Della Vecchia, Stefano Doccini, Maria Marchese, Filippo M. Santorelli, Peter M. van Hasselt, Esther Sammler, Monther Abu-Remaileh

**Affiliations:** Department of Chemical Engineering, Stanford University, Stanford, CA, USA; Department of Genetics, Stanford University, Stanford, CA, USA; Institute for Chemistry, Engineering and Medicine for Human Health (Sarafan ChEM-H), Stanford University, Stanford, CA, USA; Arc Institute, Palo Alto, CA, USA; Stanford Biophysics Program, Stanford University, Stanford, CA, USA; Department of Biochemistry, Stanford University School of Medicine, Stanford, CA, USA; Neurosciences Interdepartmental Program, Stanford University, Stanford, CA, USA; Medical Research Council Protein Phosphorylation and Ubiquitylation Unit, School of Life Sciences, University of Dundee, Dow Street, Dundee DD1 5EH, UK; Harvard Medical School, Boston, MA, USA; Department of Chemistry, Stanford University, Stanford, CA, USA; Molecular Medicine, IRCCS Fondazione Stella Maris, Calambrone, Pisa 56128, Italy; Department of Metabolic Diseases, Wilhelmina Children’s Hospital, University Medical Center Utrecht, Utrecht, the Netherlands; Utrecht Batten lab, University Medical Center Utrecht, Utrecht, the Netherlands; The Phil & Penny Knight Initiative for Brain Resilience, Wu Tsai Neurosciences Institute, Stanford University, Stanford, CA, USA

## Abstract

Lipid recycling in the lysosome relies on bis(monoacylglycero)phosphate (BMP), a unique lysosomal lipid that is depleted in Batten disease and altered in several neurodegenerative disorders. The BMP precursor lysophosphatidylglycerol (LPG) is made in the endoplasmic reticulum by CLN8 and must then reach the lysosome, where CLN5 uses it to synthesize BMP, but how it crosses the lysosomal membrane has remained elusive. Here we report that the Batten disease gene product CLN7/MFSD8 is the lysosomal LPG transporter. *CLN7*-deficient cells accumulate LPG extralysosomally, are depleted of lumenal LPG, thus fail to synthesize BMP even when CLN5 is supplied. CLN7 is necessary for LPG uptake into isolated lysosomes and sufficient to transport LPG when heterologously expressed in *Xenopus* oocytes, acting through two conserved arginines, of which R465 is mutated in CLN7 disease, that coordinate the LPG headgroup and are required for transport. Importantly, lysosomes from patients with CLN7 Batten disease show the same signature. Our study resolves the missing step that gatekeeps BMP biosynthesis, bridging its cytoplasmic and lysosomal arms, and shows that Batten disease, the most common form of childhood neurodegeneration, converges on BMP dyshomeostasis.

## Introduction

Lysosomes are the principal recycling center in the cell^1,2^. They degrade macromolecules and faulty organelles to maintain cellular homeostasis^3^. Of their substrates, lipids represent a major class whose proper recycling in the lysosome is orchestrated by multiple hydrolases, cofactors, and transporters to prevent substrate and product accumulation^4^. Loss-of-function mutations in genes encoding lysosomal proteins cause more than 50 inherited lysosomal storage disorders (LSDs), a large fraction of which manifest with neurological symptoms and some cause early-onset neurodegeneration^5^. Among these, the neuronal ceroid lipofuscinoses (NCLs), collectively termed Batten disease, are the most common neurodegenerative disorders of childhood and are defined by the intralysosomal accumulation of autofluorescent ceroid lipofuscin, progressive neurodegeneration, and premature death^6,7^. Batten disease is caused by mutations in at least 13 different genes (*CLN1* to *CLN14*), many of which have had unknown function until recent years, which impeded both mechanistic understanding and the development of targeted therapies^7,8^.

Several of the NCL proteins have been recently shown to converge on the biosynthesis of bis(monoacylglycerol)phosphate (BMP)^9,10^. BMP is an unusual anionic phospholipid enriched in the intraluminal membranes of late endosomes and lysosomes, where it activates lipid hydrolases, maintains cholesterol homeostasis, and sustains organelle function^11^. First isolated in 1967^12^, it was recognized soon afterward to carry a noncanonical *S,S* glycerol configuration found in no other mammalian phospholipid^13^. This configuration, together with esterification at the *sn*-2,*sn*-2’ positions, is what allows BMP to resist the phospholipase activity of the lysosomal lumen^14,15^. BMP levels are altered in numerous LSDs and in common neurodegenerative diseases, and BMP deficiency impairs lysosomal lipid catabolism^10,16,17^.

The machinery for BMP synthesis remained elusive for more than five decades until it has recently been resolved, and it is distributed across NCL proteins acting in two compartments. In the endoplasmic reticulum (ER), CLN6 is a Ca²⁺-dependent epimerase that inverts glycerophosphoglycerol (GPG) from the *R,S* to the *S,S* configuration, establishing the right BMP stereochemistry before acyl chains are added^18,19^. CLN8 then acylates *S,S*-GPG to generate *S,S*-lysophosphatidylglycerol (*S,S*-LPG), the direct BMP precursor, and does so stereo-selectively^20,21^. Within the lysosome, CLN5 uses two LPG molecules to synthesize BMP with *S,S*-GPG as a by-product^9^. A fourth NCL protein, CLN3, is required for the lysosomal egress of glycerophosphodiesters including GPG, potentially allowing it to fuel BMP synthesis^22^. Four Batten disease genes thus act within the BMP pathway.

A major step remains elusive: while the BMP precursor LPG is synthesized in the ER, it is utilized in the lysosomal lumen. It must therefore cross the lysosomal membrane, and no transporter for it has been identified. Precedence for lysophospholipid transport by major facilitator superfamily (MFS) proteins is well established. At the blood-brain barrier, MFSD2A carries lysophosphatidylcholine bearing docosahexaenoic acid into the brain, and its loss causes microcephaly^23^; structural and biochemical work has defined its sodium-coupled, flippase-like mechanism^24–27^. In the lysosome, SPNS1 exports lysophosphatidylcholine and lysophosphatidylethanolamine to support phospholipid salvage in the cytosol^28,29^. A lysosomal LPG importer would deliver a lysophospholipid into the lumen to serve biosynthesis rather than outward to serve recycling.

Here we establish CLN7/MFSD8, a batten disease gene product and a frontotemporal dementia risk factor^30,31^ as the lysosomal transporter of the BMP precursor LPG. *CLN7*-deficient cells demonstrate severe depletion of BMP, and lysosomal immunopurification shows that they are depleted of lysosomal LPG while LPG accumulates extralysosomally. Isotope tracing with d10-GPG shows that LPG synthesized in *CLN7*-deficient cells is not accessible to CLN5 in the lysosome. Using lysosomal uptake as well as transport assays in *Xenopus* oocytes, we establish that CLN7 is necessary and sufficient to transport LPG into the lysosome. Consistent with this function, *CLN7*-null human iPSC-derived neurons are depleted of lysosomal BMP and LPG, and patients with CLN7 Batten disease have lower BMP levels and severe depletion of LPG in the lysosome, with significant accumulation in body fluids. CLN7 thus gatekeeps the BMP biosynthesis through its role as a lysosomal LPG transporter. Our findings place a fifth Batten disease gene in a single, now-continuous biochemical pathway that runs from the ER to the lysosomal lumen.

## Results

### CLN7 loss reduces BMP and lysosomal LPG levels

Loss of several NCL genes disrupts lipid metabolism^9,18–22^. To define the lipid alterations caused by loss of CLN7, we generated *CLN7*-knockout HEK293T cells by CRISPR-Cas9 along with an addback line re-expressing 3xFLAG-EGFP-CLN7 (AB) (**fig. S1, A and B**). Untargeted whole-cell lipidomics identified BMP as the lipid class most prominently depleted in *CLN7*-knockout cells relative to wild-type, with LPG species among those increased (**Fig. 1A**).

**Figure 1.**
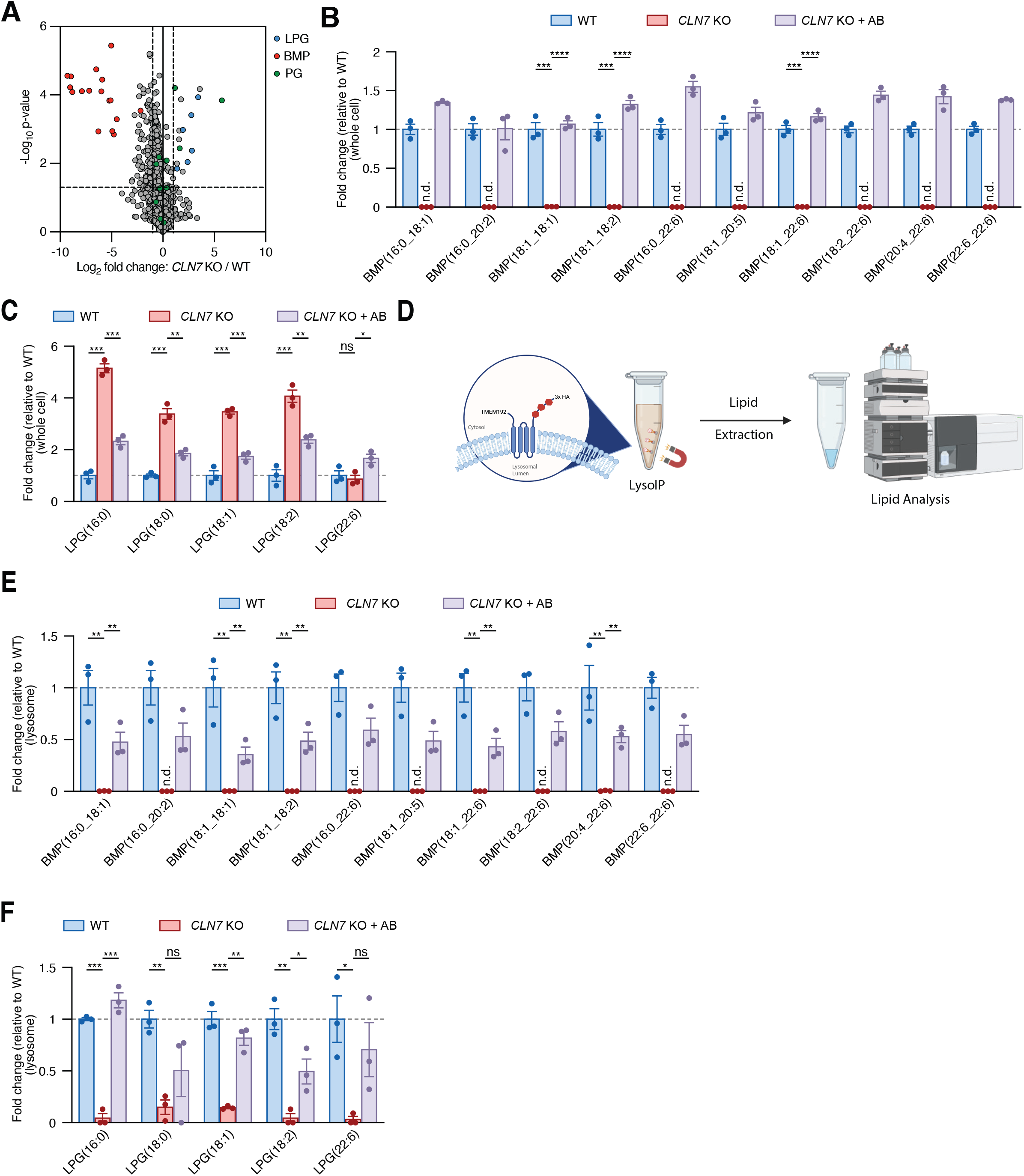
CLN7 loss reduces BMP and lysosomal LPG levels. **(A)** Untargeted lipidomics of whole-cell extracts from WT and *CLN7* KO HEK293T cells, shown as a volcano plot of log_2_ fold change (*CLN7* KO / WT) against -log_10_ *P*-value. LPG, BMP and PG species are highlighted; Data in table S1. *P*-values by Student’s t-tests. Untargeted quantitation volcano plots normalized by constant median normalization. Volcano plot vertical dotted lines presented at fold change = 0.5x and 2x. Volcano plot horizontal dotted line presented at p-value = 0.05 (−log10 p-value = 1.301). **(B and C)** Targeted LC-MS/MS of BMP (B) and LPG (C) species in whole-cell extracts of WT HEK293T cells, *CLN7* KO cells, and *CLN7* KO cells re-expressing 3xFLAG-EGFP-CLN7 (addback, AB). **(D)** Schematic of lysosome immunopurification (LysoIP) and lipid analysis. **(E and F)** Targeted LC-MS/MS of BMP (E) and LPG (F) species in lysosomes immunopurified from the same cells as in B and C. (B, C, E, F) Values are fold change relative to the WT mean after normalization to D7-PG and, for LysoIP samples, after subtraction of the genotype-matched mock IP. Data are mean ± SEM; points are individual samples (*n* = 3 per genotype). Species not detected are plotted at 0. Lines connect the groups compared: CLN7 KO vs WT, and CLN7 KO + AB vs CLN7 KO. Student’s two-tailed unpaired t-test, Benjamini–Hochberg-corrected across the species in each panel, separately for each comparison. *P < 0.05; **P < 0.01; ***P < 0.001; ****P < 0.0001; ns, not significant; n.d., not detected in any replicate.

Targeted LC-MS/MS confirmed the BMP depletion in *CLN7*-knockout cells and re-expression of CLN7 restored BMP levels to at least wild-type abundance across detected species, ruling out a clonal effect (**Fig. 1B**). Targeted analysis of LPG, the direct precursor of BMP, also confirmed its accumulation across most of the detected species, with re-expression of CLN7 significantly reducing the levels of LPGs that accumulate (**Fig. 1C**).

To further investigate this phenotype, we measured these lipids in the lysosome. To this end, we used lysosomal immunopurification (LysoIP) to isolate intact lysosomes from cells stably expressing the LysoTag (TMEM192-3xHA), with genotype-matched untagged cells as a mock-IP background control (**Fig. 1D** and **fig. S1C**)^32^. Consistent with its restricted endolysosomal localization, BMPs were depleted in the lysosome similar to whole cell (**Fig. 1E**). However, contrary to whole-cell levels, lysosomal LPG was surprisingly depleted (**Fig. 1F**). Of importance, CLN7 re-expression significantly restored BMP and most LPG levels in the lysosome.

### CLN7 functions upstream of CLN5 in the BMP synthesis pathway

Our results suggest that *CLN7*-deficient cells can synthesize LPG but unable to deliver it to the lysosomal lumen to be used by CLN5 for BMP synthesis. To directly test this hypothesis, we deployed metabolic labelling using the racemic deuterated GPG (d10-GPG), which enters the pathway upstream of both ER enzymes CLN6 and CLN8 (**Fig. 2A**). Wild-type cells robustly synthesize d10-BMP (18:1_18:1) from d10-GPG, whereas *CLN7*-knockout cells showed no synthesis, a deficit as severe as that of *CLN5*-knockout cells and fully reversed by CLN7 re-expression (**Fig. 2B**). Interestingly, while the tracer-derived d10-LPG 18:1 rose 22-fold in *CLN7*-knockout cells and 67-fold in *CLN5*-knockout cells (**Fig. 2C**), d10-PG (18:1_18:1) rose 23-fold in *CLN7*-knockout cells, with only minimal increase in *CLN5*-knockout cells (**fig. S2A**). This result indicates that CLN7-deficient cells, unlike CLN5-deficient ones, synthesize LPG that is unable to be delivered to the lysosome and becomes accessible to lysophosphatidylglycerol acyltransferase 1 (LPGAT1) for PG synthesis in the cytoplasm^33^.

**Figure 2.**
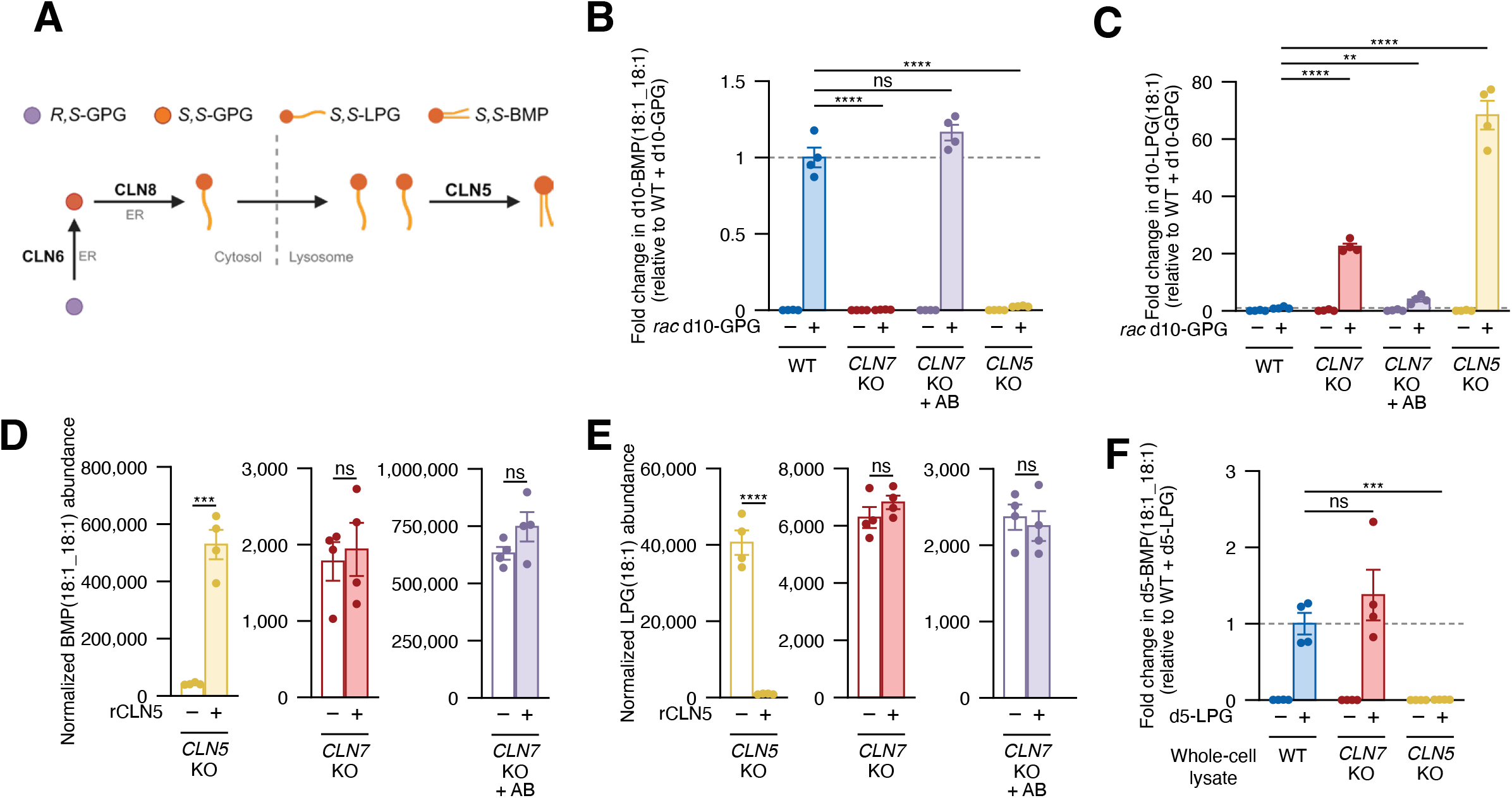
CLN7 functions upstream of CLN5 in the BMP synthesis pathway. **(A)** Schematic of BMP synthesis from GPG. CLN6 is epimerase and CLN8 acylates GPG to LPG in the ER; LPG crosses into the lysosome, where CLN5 condenses two molecules into BMP. **(B and C)** Metabolic labeling with racemic d10-glycerophosphoglycerol (*rac* d10-GPG). WT, *CLN7* KO, *CLN7* KO + AB and *CLN5* KO cells were left untreated (−) or supplemented with *rac* d10-GPG (+); then d10-BMP(18:1_18:1) **(B)** and d10-LPG(18:1) **(C)** were measured in whole-cell extracts. Values are fold change relative to the mean of supplemented WT (dashed line). Brackets compare each supplemented genotype with supplemented WT; untreated groups were not tested. **(D and E)** Supplementation with recombinant CLN5 (rCLN5). *CLN5* KO, *CLN7* KO and *CLN7* KO + AB cells were left untreated (−) or supplemented with rCLN5 (+); then BMP(18:1_18:1) **(D)** and LPG(18:1) **(E)** were measured in whole-cell extracts and are shown as normalized abundance, each genotype on its own axis. Brackets compare supplemented with untreated cells of the same genotype. **(F)** d5-BMP(18:1_18:1) synthesis in whole-cell lysates of WT, *CLN7* KO and *CLN5* KO cells incubated without (−) or with (+) 10 µM d5-LPG. Values are fold change relative to WT incubated with d5-LPG (dashed line). Brackets compare each genotype with WT, both incubated with d5-LPG. (B to F) Peak areas were normalized to the D7-PC (B, C and F) or D7-PG (D and E) internal standard in the same injection. Data are mean ± SEM; dots are individual wells (*n* = 4 per group). Two-tailed unpaired *t* test with Benjamini-Hochberg correction across the comparisons in each panel. \**P* < 0.05, \*\**P* < 0.01, \*\*\**P* < 0.001, \*\*\*\**P* < 0.0001; ns, not significant.

CLN7-deficient cells have been reported to have reduced levels of CLN5 protein caused by enhanced cysteine-protease degradation^34^. To this end, we asked whether the BMP depletion might simply reflect the loss of CLN5. While inhibiting cysteine proteases with E64 increased CLN5 levels to those of the wild-type cells, it did not restore BMP levels in *CLN7*-knockout cells, but caused further decrease if any (**fig. S2, B and C**). To confirm these results, we directly supplemented CLN5 protein to CLN7-deficient cells. Recombinant CLN5 restored BMP levels and reduced LPG in *CLN5*-knockout cells, confirming successful delivery and robust activity of the supplied protein. However, CLN5 protein supplementation failed to increase BMP levels in *CLN7*-knockout cells (**Fig. 2, D and E**). Finally, to test if *CLN7*-knockout cells retain the BMP synthetic machinery, we performed BMP synthesis from d5-*S,S*-LPG (d5-LPG) in whole-cell and lysosomal lysates to bypass any need for membrane transport step. CLN7-knockout whole-cell lysates were indistinguishable from those of the wild-type, whereas *CLN5*-knockout lysates produced almost no BMP (**Fig. 2F** and **fig. S2D**). Similarly, CLN7-deficient lysosomal lysates retained most of their synthesis capacity while *CLN5*-knockout lysates were unable to produce any BMP (**fig. S2E and F**). Altogether, these results indicate that CLN7 functions upstream of CLN5 in BMP biosynthesis and is required to enable CLN5 access to its LPG substrate.

### CLN7 is required for LPG import into the lysosome

To directly test if CLN7 is required for LPG import, we leveraged *CLN5*-knockout cells whose lysosomes accumulate LPG^9^. Indeed, while CLN5-deficient lysosomes show high LPG accumulation across all detected species, CLN7 depletion in these cells completely abolishes lysosomal LPG accumulation to levels similar to those of CLN7-deficient lysosomes (**Fig. 3A**). Of importance, re-expression of CLN7 in double-knockout cells leads to re-accumulation of LPG in lysosomes lacking CLN5 (**Fig. 3A**). These results indicate that LPG delivery to the lysosome is dependent on CLN7 and further strengthen its position upstream of CLN5 in BMP biosynthesis.

**Figure 3.**
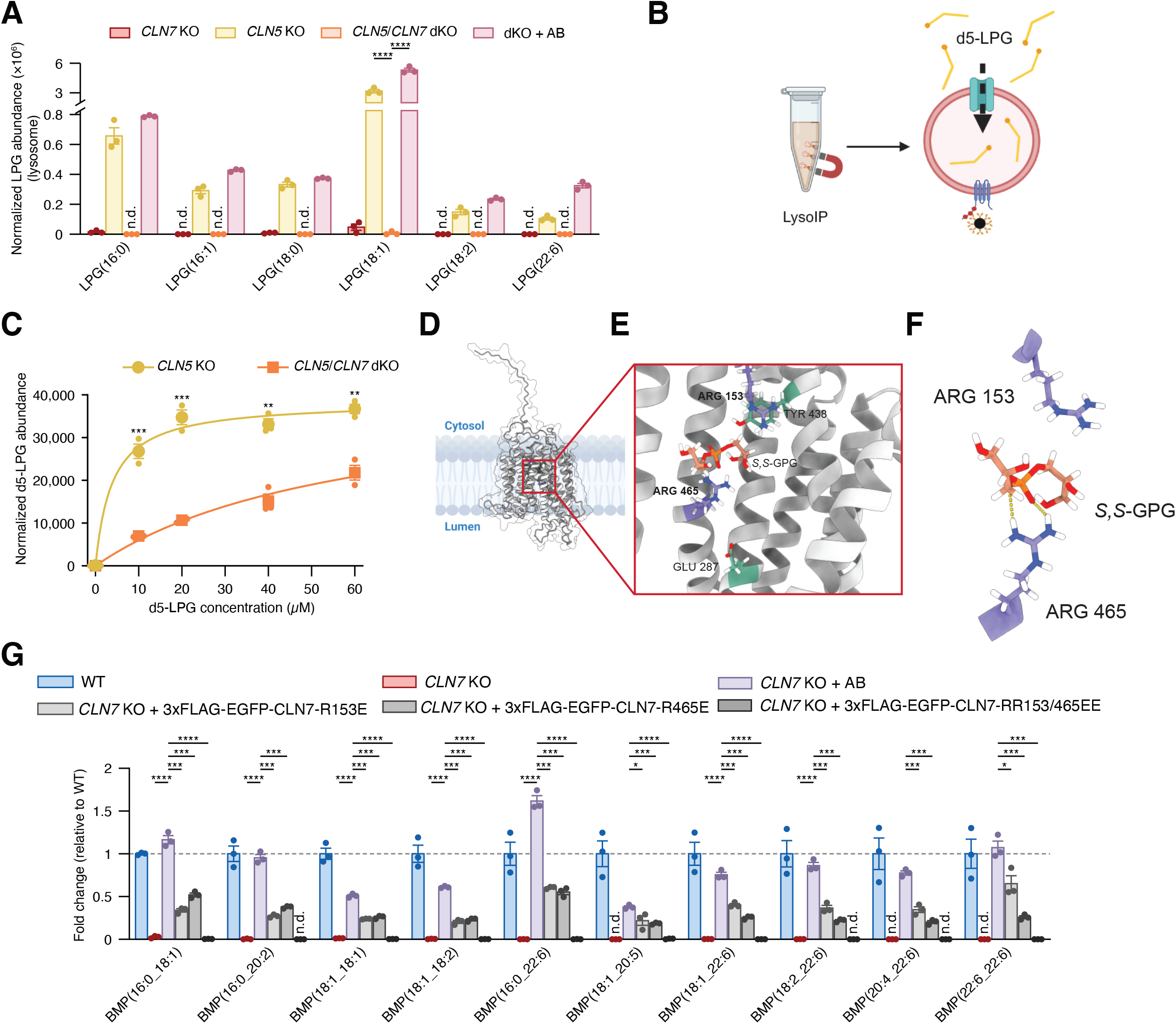
CLN7 is required for LPG import into the lysosome. **(A)** LPG species in lysosomes (LysoIP) of HEK293T CLN7 KO, CLN5 KO, CLN5/CLN7 double-KO (dKO) and dKO cells re-expressing 3xFLAG-EGFP-CLN7 (dKO + AB). Lipids were acquired by untargeted LC–MS, and LPG species were quantified by targeted extraction. Peak areas were normalized to D7-PG (SplashMix PG(15:0_18:1)-d7) in the same injection, and the mean of the genotype-matched mock IP was subtracted (values below zero set to zero). Bars show mean ± SEM; dots show individual dishes (*n* = 3 per genotype). n.d., not detected above the mock IP in any sample; comparisons involving an n.d. group were not tested. Lines connect the bars compared: *CLN5* KO vs dKO; dKO vs dKO + AB. Student’s two-tailed unpaired t-test, Benjamini–Hochberg-adjusted across the tested species, separately for each comparison. ****P < 0.0001. **(B)** Schematic of the lysosomal uptake assay. **(C)** d5-LPG uptake into isolated lysosomes. Lysosomes isolated by LysoIP from *CLN5* KO or *CLN5*/*CLN7* dKO (dKO) cells were incubated with 0 to 60 µM d5-LPG, and lysosome-uptaken d5-LPG(18:1) was measured. Peak areas were normalized to the internal standard PG(15:0_18:1)-d7 (D7-PG) in the same injection. Symbols show mean ± SEM; dots show individual samples (*n* = 3 per genotype and concentration). Asterisks compare *CLN5* KO with dKO at each concentration by Student’s two-tailed unpaired *t* test, Benjamini-Hochberg-corrected across the four concentrations. **(D)** Schematic of CLN7 topology in the lysosomal limiting membrane. Both the N- and C-termini of CLN7 face the cytosol, and the AlphaFold model adopts a lumen-open conformation. **(E)** Docking of *S,S*-GPG, the LPG headgroup, into the pocket shows direct ionic interactions with Arg465 and close proximity to Arg153 (both in purple). Nearby predicted mediators of these arginine interactions, Tyr438 and Glu287, are shown in green. **(F)** Coordination of the *S,S*-GPG headgroup by Arg153 and Arg465 in the central cavity of the CLN7 model. **(G)** Targeted LC-MS/MS of BMP species in whole-cell extracts of WT HEK293T cells, *CLN7* KO cells, and *CLN7* KO cells expressing 3xFLAG-EGFP-CLN7, 3xFLAG-EGFP-CLN7-R153E, 3xFLAG-EGFP-CLN7-R465E or 3xFLAG-EGFP-CLN7-RR153/465EE. Each peak area was normalized to endogenous PC(18:0_18:1) measured in the same injection. Values are fold change relative to the WT mean (dashed line). Data are mean ± SEM; dots show individual wells (*n* = 3 per genotype). *CLN7* KO cells and each mutant were compared with *CLN7* KO cells expressing 3xFLAG-EGFP-CLN7 by Student’s two-tailed unpaired *t* test, Benjamini-Hochberg-corrected across the species in the panel, separately for each comparison. n.d., not detected in any replicate and therefore not tested. (A, C and G) \**P* < 0.05, \*\**P* < 0.01, \*\*\**P* < 0.001, \*\*\*\**P* < 0.0001; ns, not significant.

CLN7 (MFSD8) is a lysosomal membrane protein of the major facilitator superfamily (MFS) with twelve predicted transmembrane domains^35^. Based on this and our results, we hypothesized that CLN7 is the missing LPG transporter that gatekeeps BMP biosynthesis in the lysosome. To directly test this hypothesis, we first asked whether CLN7 is necessary for lysosomal uptake of LPG. To this end, we leveraged CLN5-deficient background that allows the monitoring of LPG uptake without the confounding effect of its immediate conversion into BMP. Immunopurified lysosomes from *CLN5*-knockout cells uptake d5-LPG in a concentration-dependent manner and achieve saturation between 10-20 µM, concentrations at which lysosomes lacking both CLN5 and CLN7 shows very minimal LPG signal with no saturation up to 60 µM, a behavior consistent with transport activity (**Fig. 3, B and C**). Of importance, detected species behaved linearly with equivalent lysosomal input as determined by the abundant lipid PC(18:1_18:1) (**fig. S3, A and B**). We next looked for potential residues that mediate CLN7 function. To this end, we docked *S,S*-GPG, the backbone of LPG, into a structural model of the protein (**Fig. 3D-F**)^36–40^. GPG occupied the central cavity of the MFS fold with its glycerophosphate headgroup coordinated by two arginines, R153 and R465, contributed by the N- and C-terminal halves of the fold (**Fig. 3, E and F**). Both residues are among the most conserved in CLN7 (**fig. S3, C and D**), and R465 is mutated in CLN7 disease^41^. Consistent with a role in substrate recognition and transport, re-expression of 3xFLAG-EGFP-CLN7-R153E or 3xFLAG-EGFP-CLN7-R465E only partially rescued whole-cell BMP and LPG levels (**Fig. 3G and fig. S3E**), whereas the double mutant 3xFLAG-EGFP-CLN7-RR153/465EE failed to rescue either lipid (**Fig. 3G and fig. S3E**), suggesting that R153 and R465 jointly coordinate the LPG headgroup and that both are required for transport. Of importance, all the mutants localized to the lysosome (**fig. S3F**). Altogether, these results indicate that CLN7 is necessary for LPG transport across the lysosomal membrane, a function essential for BMP biosynthesis.

### CLN7 is a lysosomal LPG transporter

Our results establish that LPG delivery to the lysosomal lumen requires CLN7. To test whether CLN7 is sufficient, i.e. directly transport LPG, we turned to heterologous expression in *Xenopus* oocytes, a long-established system for testing transporter sufficiency^42–44^. To this end, we characterized the oocyte system and found abundant BMP and LPG species with similar acyl composition as in human cells, indicating the presence of BMP synthesis machinery (**Fig. 4A** and fig. **S4A**). Indeed, incubating lysates from *Xenopus* oocytes with d5-LPG led to robust synthesis of d5-BMP (**Fig. 4B**). Of importance, the synthesis capacity was not altered by the experimental conditions used below (**Fig. 4B**), thus we leveraged BMP synthesis to monitor LPG transport to avoid confounding effects from the stickiness of LPG lipids to oocyte membrane (**Fig. 4C**). We first redirected CLN7 and the lysosomal dipeptide transporter MFSD1^45^ (a specificity control) to the plasma membrane by mutating the dileucine motif required for their lysosomal targeting (CLN7^LL/AA^ and MFSD1^LL/AA^; see Methods^35^), and confirmed surface localization of both in oocytes (**fig. S4B**)

**Figure 4.**
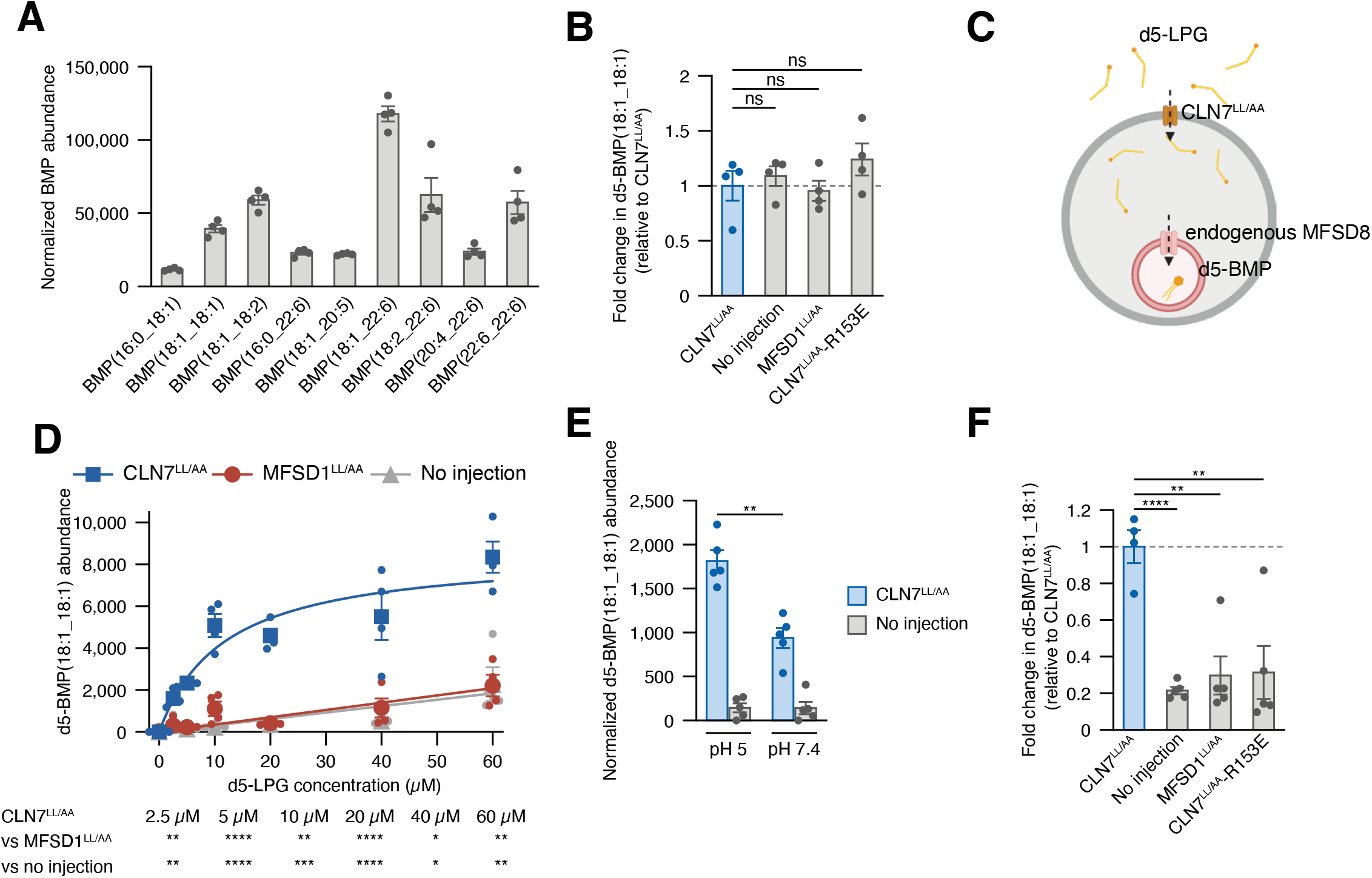
CLN7 is a lysosomal LPG transporter. **(A)** Endogenous BMP species in single non-injected *Xenopus* oocytes. Bars show mean ± SEM; points are individual oocytes (*n* = 4, one oocyte per sample). **(B)** d5-BMP synthesis in oocyte lysates. Lysates of oocytes injected with cRNA encoding sorting-deficient CLN7 (CLN7^LL/AA^), CLN7^LL/AA^-R153E or MFSD1^LL/AA^, or left non-injected, were incubated with 10 µM d5-LPG. d5-BMP(18:1_18:1) is shown as fold change relative to the CLN7^LL/AA^ mean (dashed line). Bars show mean ± SEM; points are individual lysates (*n* = 4 per group). Each group was compared with CLN7^LL/AA^ by Student’s two-tailed unpaired *t* test, Benjamini-Hochberg-corrected across the three comparisons. **(C)** Schematic of LPG transport by CLN7^LL/AA^ at the oocyte plasma membrane and its conversion to BMP by endogenous machinery. **(D)** CLN7 is sufficient for LPG entry into intact oocytes. Oocytes injected with CLN7^LL/AA^ or MFSD1^LL/AA^ cRNA, and non-injected oocytes, were incubated at pH 5 with 0 to 60 µM d5-LPG, and d5-BMP(18:1_18:1) was measured in single oocytes as a readout of LPG entry. Mean ± SEM; points are individual oocytes (*n* = 4 per group and concentration). Curves are Michaelis-Menten fits to all oocytes. The table below the graph compares CLN7^LL/AA^ with MFSD1^LL/AA^ and with non-injected oocytes at each concentration by Student’s two-tailed unpaired *t* test, Benjamini-Hochberg-corrected across the six concentrations within each comparison. **(E)** Oocytes injected with CLN7^LL/AA^ cRNA, and non-injected oocytes, were incubated with 5 µM d5-LPG at pH 5 or pH 7.4, and d5-BMP(18:1_18:1) was measured in single oocytes. Bars show mean ± SEM; points are individual oocytes (*n* = 5 per group, one oocyte per sample). Lines compare pH 5 with pH 7.4 within each group by Student’s two-tailed unpaired *t* test, Benjamini-Hochberg-corrected across the two comparisons. **(F)** R153 is required for CLN7-dependent LPG transport. Oocytes injected with CLN7^LL/AA^, MFSD1^LL/AA^ or CLN7^LL/AA^-R153E cRNA, and non-injected oocytes, were incubated with 5 µM d5-LPG, and d5-BMP(18:1_18:1) is shown as fold change relative to CLN7^LL/AA^ (dashed line). Mean ± SEM; points are individual oocytes (*n* = 5; one oocyte per sample). Lines compare each group with CLN7^LL/AA^ by Student’s two-tailed unpaired *t* test, Benjamini-Hochberg-corrected across the three comparisons. (A, B, D to F) Peak areas were normalized to the internal standard PG(15:0_18:1)-d7 (D7-PG) in the same injection. \**P* < 0.05, \*\**P* < 0.01, \*\*\**P* < 0.001, \*\*\*\**P* < 0.0001; ns, not significant.

Oocytes expressing CLN7^LL/AA^ efficiently transported d5-LPG(18:1) in a dose-dependent manner, as monitored by d5-BMP(18:1_18:1), while only baseline transport observed in non-injected or MFSD1^LL/AA^ -injected oocytes (**Fig. 4D**). Consistent with its lysosomal localization, CLN7 transport was significantly enhanced by a pH gradient (**Fig. 4E**). Consistent with the need for substrate recognition in the pocket identified in Fig. 3, CLN7^LL/AA^-R153E variant failed to transport LPG despite proper expression and membrane localization (**Fig. 4F and fig. S4B**). These experiments establish CLN7 as the lysosomal LPG transporter.

### Loss of CLN7 depletes BMP and lysosomal LPG in human neurons and patient-derived cells

To assess the physiological relevance of the LPG transport function of CLN7, we generated two independent *CLN7*-knockout clones of human iPSCs and differentiated them into neurons (iNeurons). BMP was almost completely depleted in whole-cell extracts (**fig. S5A**) and in lysosomes (**Fig. 5A**) of CLN7-deficient cells, while LPG was mostly unchanged at the whole-cell level (**fig. S5B**) but severely reduced in the lysosome (**Fig. 5B**).

**Figure 5.**
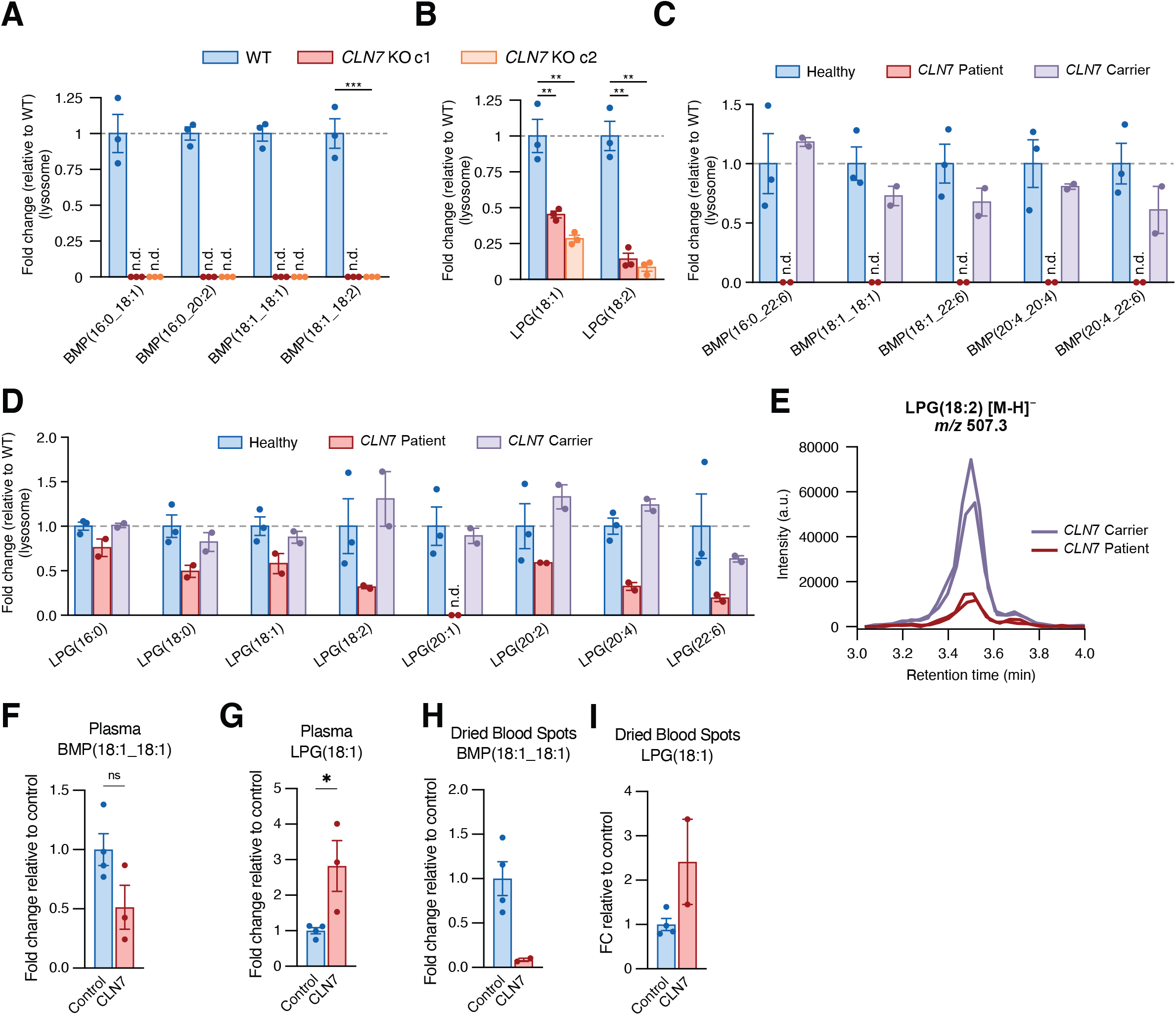
Loss of CLN7 depletes BMP and lysosomal LPG in human neurons and patient-derived cells. **(A** and **B)** BMP **(A)** and LPG **(B)** species in lysosomes derived from TMEM192-3×HA-tagged human iPSC-derived neurons (iNeurons): WT and two independent *CLN7* KO clones, c1 and c2. Values are fold change relative to the WT mean (dashed line). Points are individual replicates (*n* = 3 per genotype). Each KO clone was compared with WT by Student’s two-tailed unpaired *t* test, Benjamini–Hochberg-corrected across species and both clones within each panel. **(C** and **D)** BMP **(C)** and LPG **(D)** species in lysosomes isolated from peripheral blood mononuclear cells (PBMCs) by tagless lysosome immunopurification (TaglessIP), from healthy donors, individuals with CLN7 Batten disease, and their *CLN7* carrier parents. Values are fold change relative to the healthy mean (dashed line). Points are individual donors (*n* = 3 healthy, 2 patients, 2 carriers). Given the number of donors, no statistical testing was performed. (A to D) Peak areas were normalized to PG(15:0_18:1)-d7 (D7-PG) in the same injection (Methods). Bars show mean ± SEM. n.d., not detected in any replicate; comparisons involving an n.d. group were not tested. \**P* < 0.05, \*\**P* < 0.01, \*\*\**P* < 0.001, \*\*\*\**P* < 0.0001; ns, not significant. **(E)** Extracted ion chromatograms of representative LPG, LPG(18:2) [M−H]⁻ (*m/z* 507.3) in PBMC lysosomes from *CLN7* carriers and from patients with CLN7 Batten disease. **(F and G)** Targeted quantitation of BMP(18:1_18:1) (F) and LPG(18:1) (G) in patient plasma. Healthy control *n* = 4, CLN7 Batten disease *n* = 3. **(H and I)** Targeted quantitation of BMP(18:1_18:1) (H) and LPG(18:1) (I) in patient dried blood spots (DBS). Healthy controls *n* = 4, CLN7 Batten disease *n* = 2. **(F-I)** Fold change relative to mean of control. Data plotted as mean ± SEM. P-values by Student’s t-tests. Targeted quantitation normalized by PC(18:1_18:1).

Despite the rarity of CLN7 Batten disease, we recruited two patients and two carrier parents from two independent families, alongside three healthy participants, to measure BMP and LPG in the lysosome of the affected individuals. To this end, we performed tagless LysoIP to isolate lysosomes from peripheral blood mononuclear cells (PBMCs)^46–49^. Consistent with our cell culture results, BMP was depleted in both whole-cell and lysosomal fractions (**Fig. 5C and fig. S5C**), whereas LPG trended higher in whole-cell lysates (**fig. S5D**) but was reduced, close to detection limit for some species, in patient lysosomes (**Fig. 5, D and E**). This inversion between compartments is the signature predicted by a block in lysosomal LPG import and recapitulates what we observed in *CLN7*-knockout cells.

We next asked whether this signature is detectable in body fluids. Plasma BMP(18:1_18:1) trended lower in patients compared to healthy individuals (**Fig. 5F**), while LPG(18:1), a well-detected LPG in body fluids, was elevated 2.8-fold (**Fig. 5G**). Dried blood spots showed the same directions for both lipids, although the CLN7 group was too small for statistical testing (**Fig. 5, H and I**). Altogether, these results indicate that CLN7 performs the same transport function in human neurons and in patients, and that its loss produces a directionally distinct BMP and LPG signature in accessible material that warrants evaluation as a biomarker in a larger cohort.

## Discussion

Proper lipid recycling in the lysosome requires BMP^10^. Loss of BMP synthesis leads to severe neurodegeneration in children in a disorder called Batten disease^9,18–22,47^. Over the past three years, the BMP biosynthetic pathway has been resolved across two compartments, yet it has remained discontinuous: the precursor *S,S*-LPG is synthesized in the ER^18–21^ while the synthase that consumes it resides in the lysosomal lumen. We identify the Batten disease gene product CLN7/MFSD8 as the missing LPG transporter. CLN7 imports *S,S*-LPG across the lysosomal membrane through an arginine-coordinated headgroup site, and this single step gatekeeps BMP synthesis: in its absence, LPG accumulates in the cytosol, is diverted to PG, and BMP is depleted. CLN7 thus joins CLN6, CLN8, CLN5 and CLN3 in a continuous route running from the ER to the lysosomal lumen, placing five Batten disease genes in a single biochemical pathway (**Fig. 6**).

**Figure 6.**
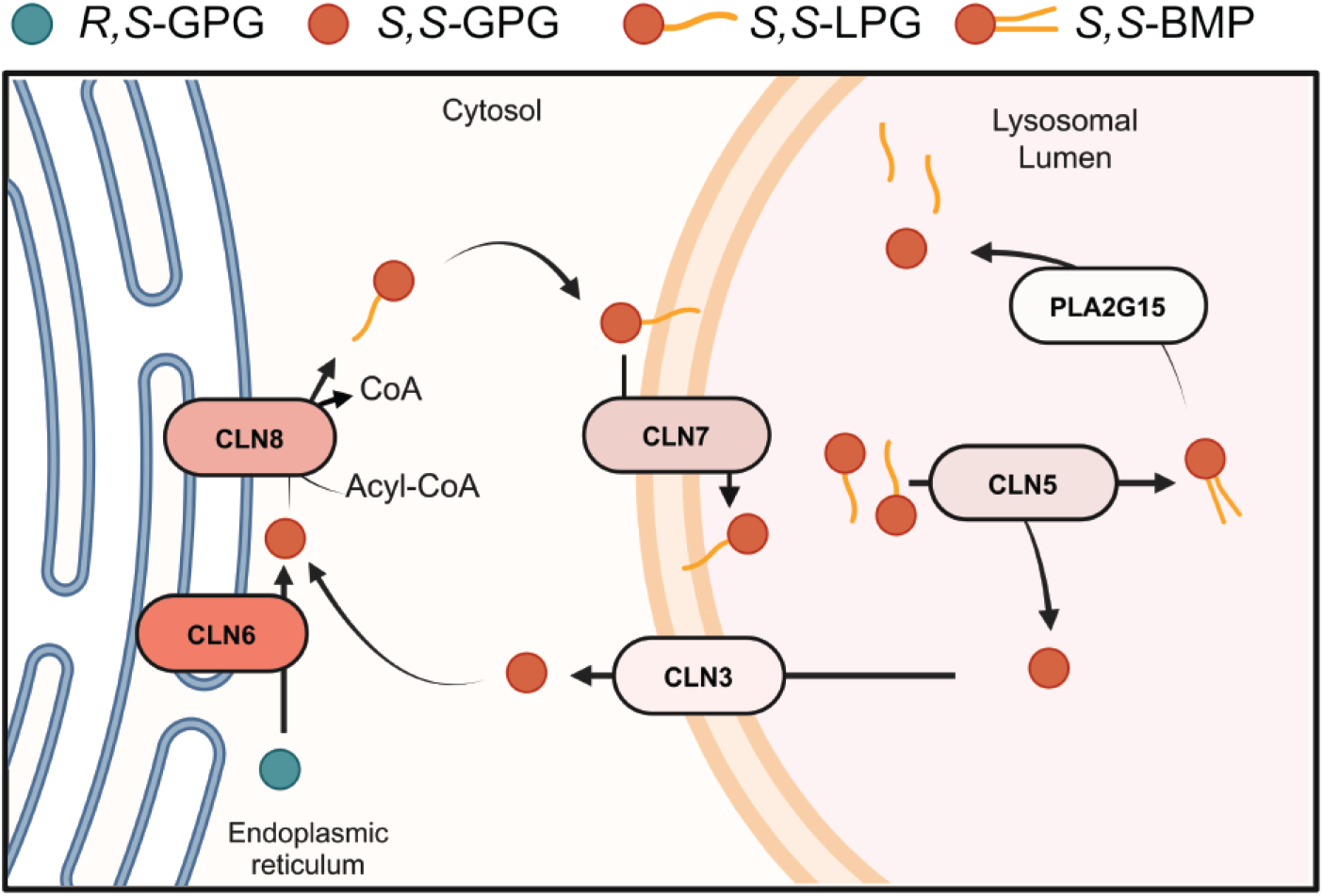
**A model for the BMP synthesis pathway**

Several questions follow. The transport mechanism is yet to be determined: CLN7 activity is enhanced by an acidic lumenal pH, but the coupling ion, stoichiometry and transport kinetics would require further structural, electrophysiological and proteoliposome-based assays^50^. CLN7 has also been reported to conduct chloride^51^; whether anion conduction and LPG translocation represent one activity or two, and whether chloride serves as a counterion for the anionic substrate, remain to be determined. How ER-derived LPG reaches the cytosolic face of the lysosome is likewise an open question, and so is the substrate range of CLN7, in particular whether CLN7 demonstrates any stereoselectivity for *S,S*-LPG.

With CLN7 becoming part of the BMP metabolism, BMP dyshomeostasis emerges as a shared metabolic defect in Batten disease and re-establishing BMP synthesis should be a major therapeutic intervention to treat these fatal conditions. Furthermore, given that *CLN7* variants are also a risk factor for frontotemporal dementia as well as inherited retinal dystrophies^52^, this pathway may extend beyond pediatric neurodegeneration^31^.

Our findings carry two immediate translational implications. First, patients with CLN7 disease exhibit depleted BMP and elevated LPG in plasma and dried blood spots, a signature that, in a larger cohort, could report pathway status and target engagement. Second, therapeutically, the epistasis we define suggests that enzyme replacement with CLN5 cannot correct BMP deficiency when the transporter is absent, so approaches for CLN7 disease must restore the transport itself or bypass it by delivering LPG or BMP directly to the lumen. More broadly, identifying the step that controls substrate entry offers a point of pharmacological access to manipulate BMP levels across the spectrum of diseases in which they might be therapeutically beneficial^10^.

## Supplementary Figures legends

**Figure S1.**
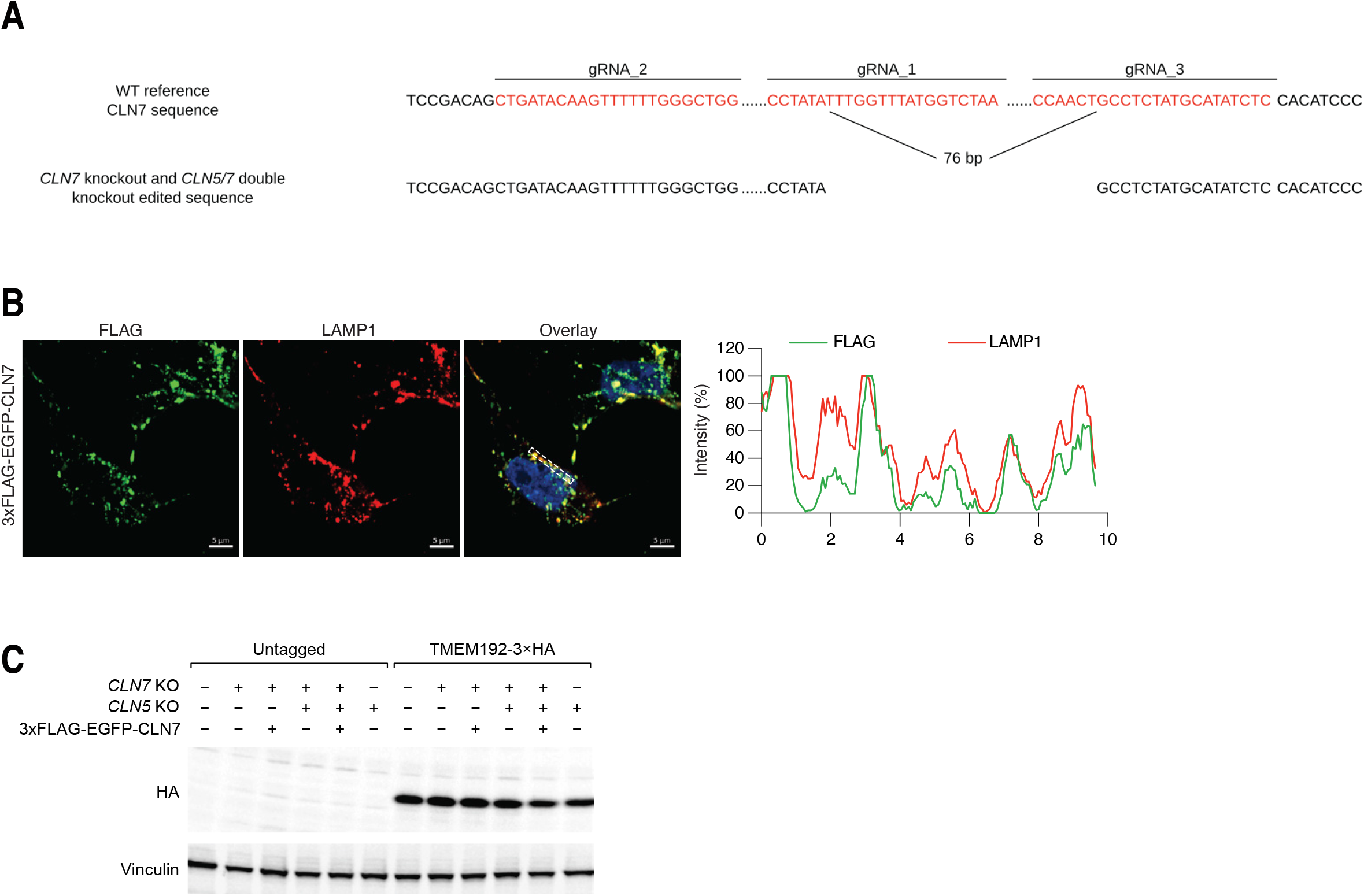
Generation and validation of CLN7 knockout, CLN7 addback and LysoIP cell lines. **(A)** CRISPR-Cas9-mediated knockout of *CLN7*. Alignment of the wild-type (WT) *CLN7* reference sequence with the edited sequence shared by *CLN7* knockout and *CLN5*/*CLN7* double-knockout cells. The edited allele contains a 76-bp deletion. gRNA target sequences are highlighted in red, with corresponding gRNAs indicated above. Flanking sequences retained in the edited allele are shown in black. The *CLN5*/*CLN7* double-knockout was generated on the previously reported *CLN5* knockout cell line^9^. **(B)** Immunofluorescence analysis to assess the co-localization of CLN7 (green) with LAMP1 (red) in HEK293T cells. A FLAG antibody was used to detect 3xFLAG-EGFP-CLN7 wildtype and mutants, see figure S3. A representative image is shown. Scale bars, 5 μm. A representative pixel intensity plot is shown for CLN7 (green) and LAMP1 (Red). **(C)** Immunoblot of whole-cell lysates for HA (TMEM192-3xHA) and vinculin (loading control), across untagged and TMEM192-3xHA tagged lines of the genotype and addback combinations indicated in the blot.

**Figure S2.**
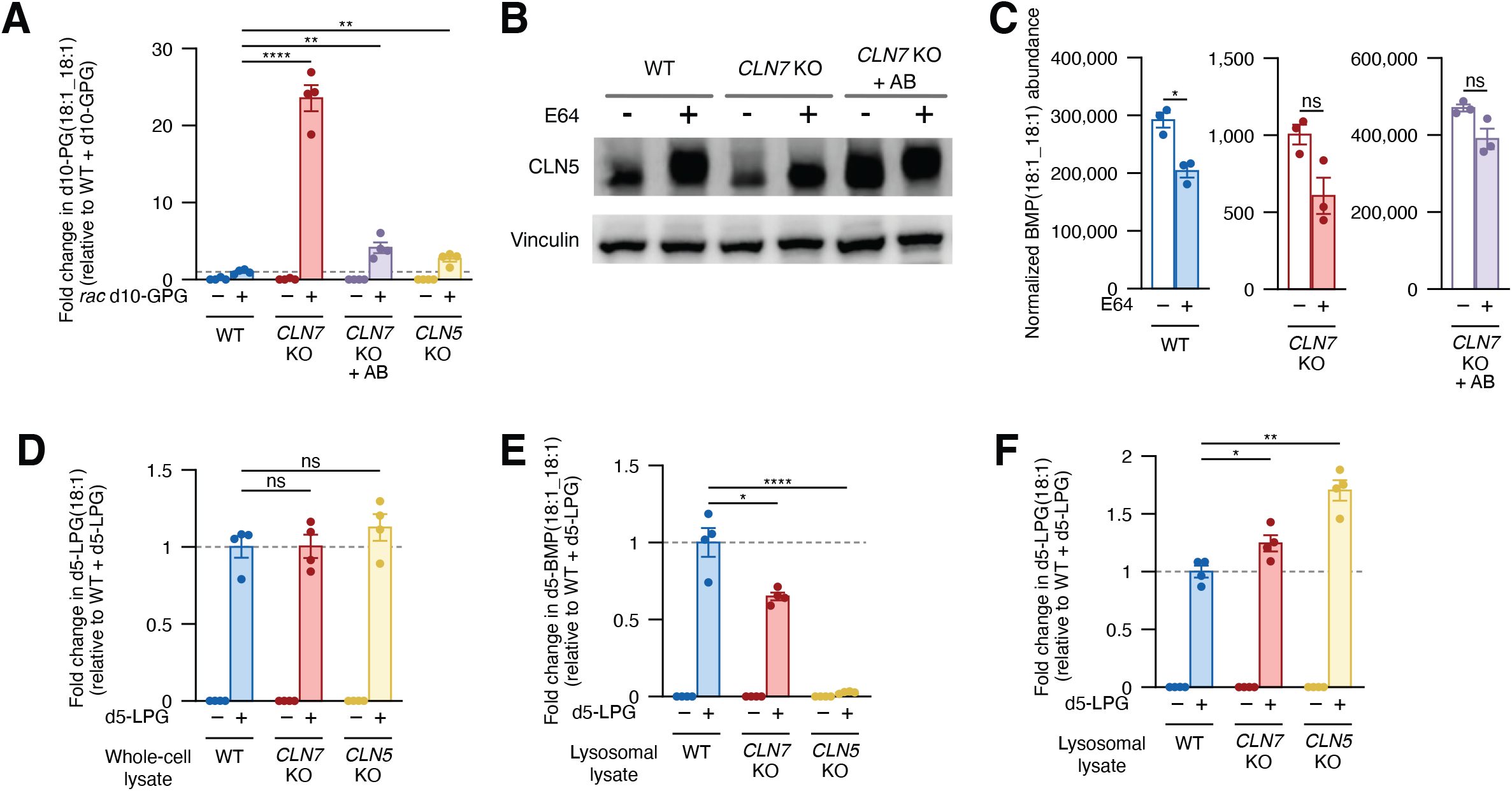
CLN7 functions upstream of CLN5. **(A)** d10-PG(18:1_18:1) in whole-cell extracts of the cells in Fig. 2, B and C, untreated (−) or supplemented with *rac* d10-GPG (+), Values are fold change relative to the mean of supplemented WT (dashed line). Statistics as in Fig. 2B. **(B)** Immunoblot for CLN5 and vinculin (loading control) in whole-cell lysates of WT, *CLN7* KO and *CLN7* KO + AB cells, untreated (−) or treated with the cysteine-protease inhibitor E64 (+). **(C)** BMP(18:1_18:1) in the genotypes in (B), untreated (−) or treated with E64 (+), shown as normalized abundance with each genotype on its own axis. Brackets compare E64-treated with untreated cells within each genotype. In *CLN7* KO cells BMP(18:1_18:1) is close to the detection limit. **(D)** d5-LPG(18:1) in the whole-cell lysates of Fig. 2F. **(E and F)** d5-BMP(18:1_18:1) **(E)** and the substrate d5-LPG(18:1) **(F)** in lysosomal lysate BMP synthesis assay of WT, *CLN7* KO, and *CLN5* KO cells incubated without (−) or with (+) 10 µM d5-LPG. Values are fold change relative to WT incubated with d5-LPG (dashed line). Brackets compare each genotype with WT, both incubated with d5-LPG; lysates incubated without d5-LPG were not tested. (A, C to F) Data are mean ± SEM; dots are individual wells (*n* = 3 in C, *n* = 4 elsewhere). Normalization and tests as in Fig. 2.

**Figure S3.**
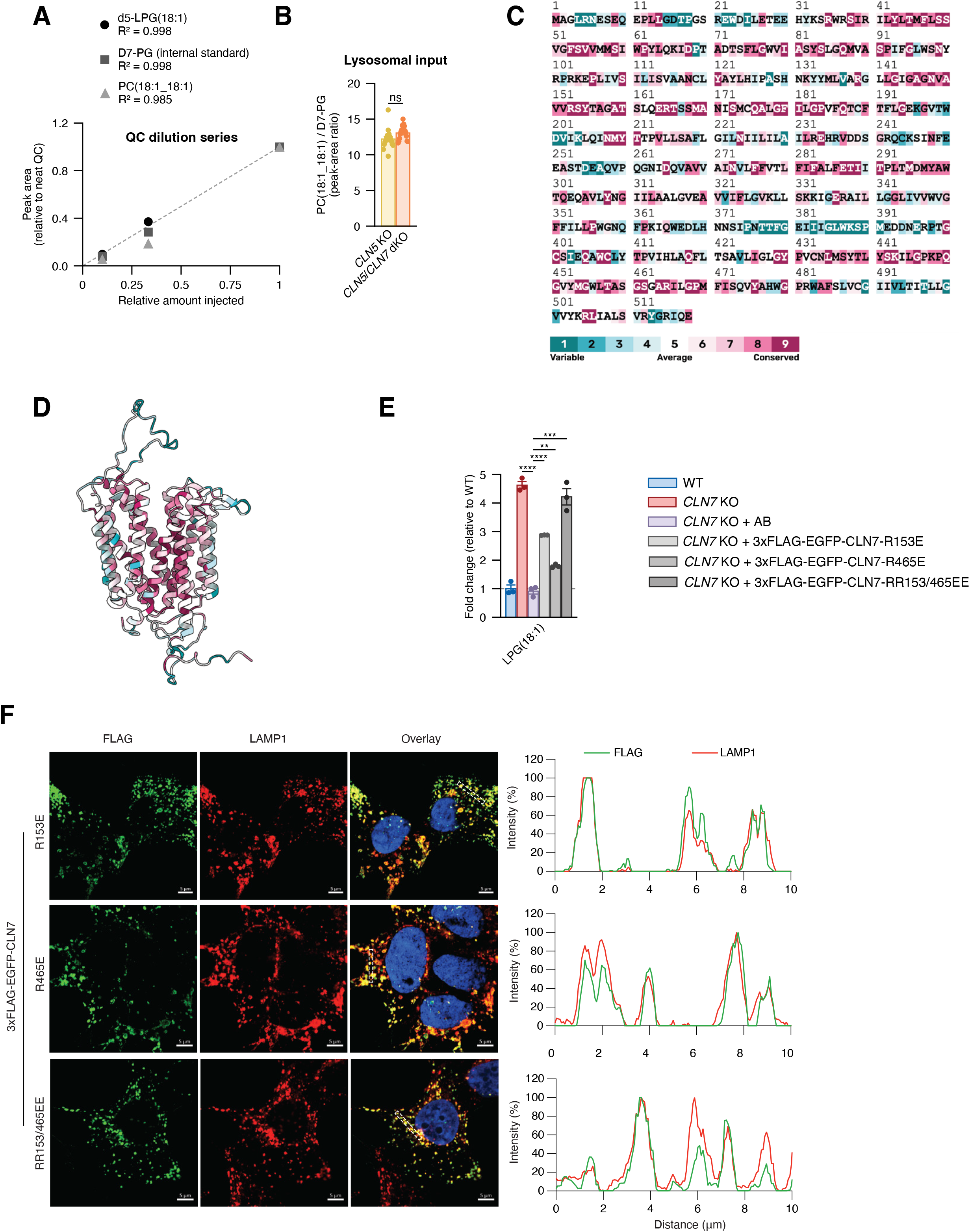
CLN7 is required for LPG uptake into the lysosome. **(A)** Linearity of the readout in the uptake run. A pooled QC extract was diluted and injected in the same sequence; peak area relative to the undiluted QC is plotted against relative amount injected. R² = 0.998 (d5-LPG(18:1)), 0.998 (D7-PG) and 0.985 (PC(18:1_18:1)). **(B)** Equal lysosomal input across genotypes in the uptake assay: endogenous PC(18:1_18:1) relative to D7-PG in each extract of Fig. 3C, all concentrations pooled. Data are presented as mean ± SEM; *n* = 15 samples per genotype. Student’s two-tailed unpaired t-test; ns, not significant. **(C)** Per-residue conservation of CLN7, scored from 1 (variable) to 9 (conserved) using ConSurf. **(D)** Conservation scores from (C) mapped onto the structural model. **(E)** as in Fig. 3G, for LPG species. *P < 0.05, **P < 0.01, ***P < 0.001, ****P < 0.0001. LPG detected with the proper linearity is reported (see methods). **(F)** Immunofluorescence analysis to assess the co-localization of the CLN7 arginine mutants with LAMP1 in HEK293T cells expressing 3×FLAG-GFP-CLN7-R153E (R153E), 3×FLAG-GFP-CLN7-R465E (R465E), or 3×FLAG-GFP-CLN7-RR153/465EE (RR153/465EE), stained for FLAG (green) and LAMP1 (red). Representative single confocal sections. Scale bars, 5 µm. Right, pixel intensity along the dashed line in the overlay for FLAG (green) and LAMP1 (red). Experiments performed as for WT in figure S1B.

**Figure S4.**
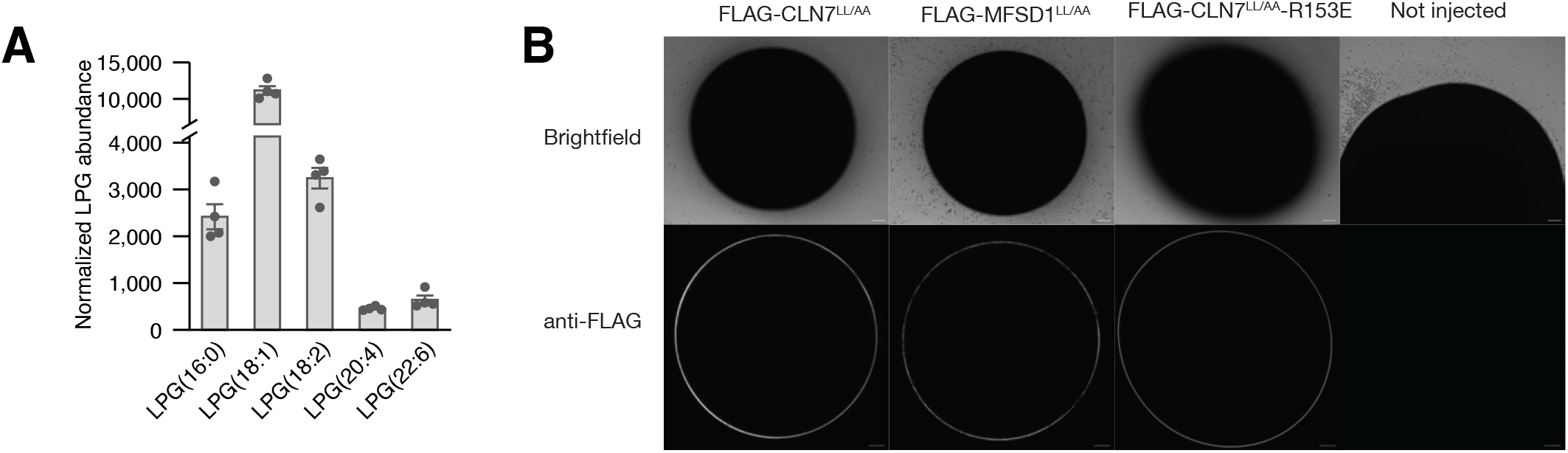
Characterization of *Xenopus* oocyte system. **(A)** Endogenous LPG species in the single non-injected *Xenopus* oocytes of Fig. 4A. Peak areas were normalized to the internal standard PG(15:0_18:1)-d7 (D7-PG) in the same injection. Bars show mean ± SEM; points are individual oocytes (*n* = 4, one oocyte per sample). **(B)** Surface delivery of the sorting-deficient constructs. Brightfield and anti-FLAG images of *Xenopus* oocytes injected with FLAG-CLN7^LL/AA^, FLAG-MFSD1^LL/AA^ or FLAG-CLN7^LL/AA^-R153E cRNA, and non-injected oocytes. Anti-FLAG signal at the oocyte periphery indicates delivery to the plasma membrane. Scale bars, 100 μm.

**Figure S5.**
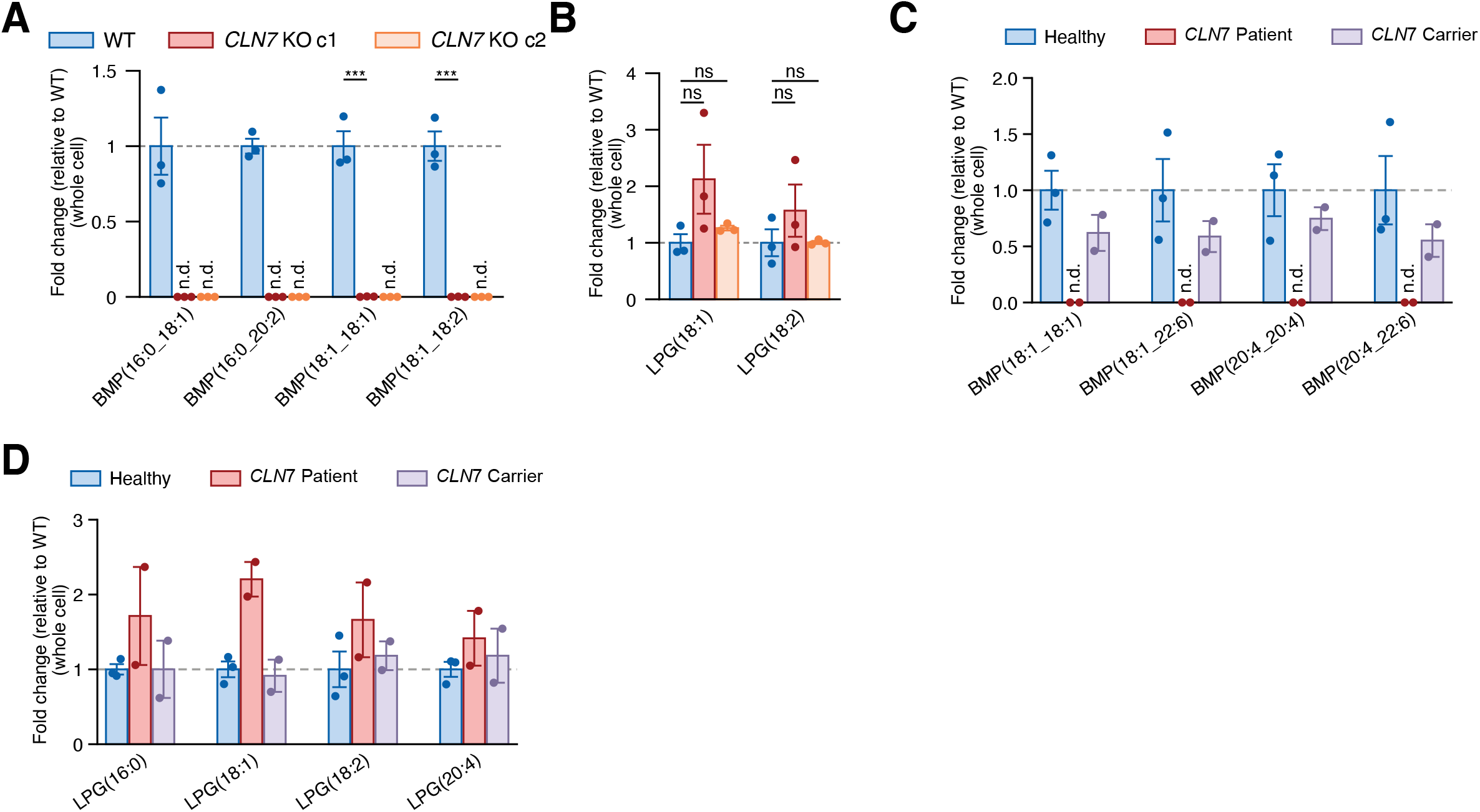
BMP and LPG in physiological system with CLN7-deficiency. **(A** and **B)** BMP **(A)** and LPG **(B)** species in whole-cell extracts of TMEM192-3×HA-tagged human iPSC-derived neurons (iNeurons): WT and two independent *CLN7* KO clones, c1 and c2. Values are fold change relative to the WT mean (dashed line). Points are individual replicates (*n* = 3 per genotype). Each KO clone was compared with WT by Student’s two-tailed unpaired *t* test, Benjamini–Hochberg-corrected across species and both clones within each panel. **(C** and **D)** BMP **(C)** and LPG **(D)** species in whole-cell extracts of peripheral blood mononuclear cells (PBMCs) from healthy donors, individuals with CLN7 Batten disease, and *CLN7* carriers. Values are fold change relative to the healthy mean (dashed line). Points are individual donors (*n* = 3 healthy, 2 patients, 2 carriers). Given the number of donors, no statistical testing was performed. **(A** to **D)** Peak areas were normalized to PG(15:0_18:1)-d7 (D7-PG) in the same injection. Bars show mean ± SEM. n.d., not detected in any replicate. When relevant, \**P* < 0.05, \*\**P* < 0.01, \*\*\**P* < 0.001, \*\*\*\**P* < 0.0001; ns, not significant.

## Supplementary Tables

Table S1: Untargeted lipidomic analysis comparing wild-type and *CLN7* knockout HEK293T cells. Related to Fig. 1A.

## Materials and Methods

### Antibodies

Mouse anti-vinculin (sc-73614, Santa Cruz Biotechnology, Dallas, TX), rabbit anti-CLN5 (ab170899, Abcam, Cambridge, UK), rabbit anti-HA (3724S, Cell Signaling Technology, Danvers, MA) were used for western blotting at a 1:1000 dilution. Mouse anti-FLAG M2 (F3165, Sigma-Aldrich, St. Louis, MO) was used for *Xenopus* oocyte staining (1:500). Rabbit anti-LAMP1 (9091T, Cell Signaling Technology, Danvers, MA) and mouse anti-FLAG M2 (mentioned earlier) were used for Immunofluorescence analysis.

### Plasmid sequences

For retroviral gene delivery

3xFLAG-EGFP-CLN7 WT

ATGGACTACAAGGACCACGACGGTGACTACAAGGACCACGACATCGACTACAAGGACGACGACGACAAGGGGCATGGCACCGGCAGCACCGGCAGCGAATTCGTGAGCAAGGGCGAGGAGCTGTTCACCGGGGTGGTGCCCATCCTGGTCGAGCTGGACGGCGACGTAAACGGCCACAAGTTCAGCGTGTCCGGCGAGGGCGAGGGCGATGCCACCTACGGCAAGCTGACCCTGAAGTTCATCTGCACCACCGGCAAGCTGCCCGTGCCCTGGCCCACCCTCGTGACCACCCTGACCTACGGCGTGCAGTGCTTCAGCCGCTACCCCGACCACATGAAGCAGCACGACTTCTTCAAGTCCGCCATGCCCGAAGGCTACGTCCAGGAGCGCACCATCTTCTTCAAGGACGACGGCAACTACAAGACCCGCGCCGAGGTGAAGTTCGAGGGCGACACCCTGGTGAACCGCATCGAGCTGAAGGGCATCGACTTCAAGGAGGACGGCAACATCCTGGGGCACAAGCTGGAGTACAACTACAACAGCCACAACGTCTATATCATGGCCGACAAGCAGAAGAACGGCATCAAGGTGAACTTCAAGATCCGCCACAACATCGAGGACGGCAGCGTGCAGCTCGCCGACCACTACCAGCAGAACACCCCCATCGGCGACGGCCCCGTGCTGCTGCCCGACAACCACTACCTGAGCACCCAGTCCGCCCTGAGCAAAGACCCCAACGAGAAGCGCGATCACATGGTCCTGCTGGAGTTCGTGACCGCCGCCGGGATCACTCTCGGCATGGACGAGCTGTACAAGGGAGGGAGCGGCCCGCGGCTCGAGATGGCAGGATTGAGAAATGAGTCTGAGCAAGAACCTCTGCTGGGGGATACTCCAGGCTCTCGTGAGTGGGATATACTGGAAACAGAGGAACACTACAAATCTAGGTGGCGGAGCATAAGAATATTGTACCTGACCATGTTCCTGTCATCAGTTGGCTTCTCCGTGGTAATGATGTCAATTTGGCCCTACTTGCAGAAAATCGACCCCACCGCCGACACCTCTTTCCTCGGTTGGGTCATAGCCAGCTACAGCCTCGGGCAGATGGTTGCGAGCCCGATTTTCGGACTCTGGTCAAACTACAGGCCTCGAAAGGAACCATTAATCGTGTCAATACTGATCAGCGTCGCTGCAAATTGTTTATACGCCTACTTGCATATTCCCGCCAGTCACAACAAGTATTATATGTTAGTGGCCAGGGGTCTCCTCGGGATTGGGGCCGGGAACGTCGCGGTGGTGCGTAGTTACACCGCCGGTGCGACATCTCTGCAAGAGAGAACTAGCAGCATGGCTAATATTTCCATGTGCCAGGCCTTGGGATTCATATTGGGCCCCGTGTTCCAAACCTGCTTCACGTTTCTGGGTGAGAAGGGCGTCACCTGGGACGTCATCAAGCTTCAAATCAATATGTACACTACTCCTGTGCTTCTCTCCGCGTTCTTAGGTATCTTGAACATCATACTCATTCTGGCAATTTTGCGCGAGCACAGAGTTGACGATAGTGGCCGGCAATGCAAGTCTATCAACTTCGAAGAGGCGTCAACCGACGAGGCACAAGTGCCTCAGGGTAACATAGATCAAGTGGCAGTGGTTGCAATTAACGTACTCTTCTTCGTCACACTTTTCATTTTCGCTCTCTTCGAGACTATTATCACGCCCCTCACCATGGACATGTACGCTTGGACACAGGAGCAGGCCGTCCTCTACAACGGAATTATTCTCGCAGCCCTGGGAGTAGAGGCTGTGGTGATCTTTCTGGGCGTGAAACTGCTGAGCAAGAAAATAGGAGAACGAGCGATCCTTCTTGGCGGGCTGATAGTGGTGTGGGTGGGTTTCTTCATTCTCCTGCCCTGGGGCAACCAGTTCCCAAAGATCCAATGGGAAGACCTGCATAACAACTCTATTCCCAACACGACTTTCGGAGAGATCATAATCGGGTTATGGAAAAGCCCTATGGAAGACGATAACGAGCGACCTACCGGCTGTTCTATCGAGCAGGCTTGGTGTCTTTATACACCCGTAATCCACTTAGCTCAATTTCTGACGAGCGCCGTTTTAATCGGGCTGGGATACCCTGTGTGTAACCTGATGTCTTACACCCTGTACAGCAAGATACTGGGCCCGAAGCCCCAAGGGGTCTATATGGGATGGCTGACCGCCAGCGGCTCCGGCGCTAGAATCCTGGGACCGATGTTTATTTCTCAGGTCTACGCACATTGGGGTCCGCGGTGGGCCTTTAGTTTGGTCTGCGGGATTATTGTTTTGACAATAACATTATTGGGCGTAGTCTATAAGCGCCTGATCGCACTCTCCGTTCGCTACGGCAGAATCCAAGAG

3xFLAG-CLN7-RR153/465EE

ATGGACTACAAGGACCACGACGGTGACTACAAGGACCACGACATCGACTACAAGGACGACGACGACAAGGGGCATGGCACCGGCAGCACCGGCAGCGAATTCGTGAGCAAGGGCGAGGAGCTGTTCACCGGGGTGGTGCCCATCCTGGTCGAGCTGGACGGCGACGTAAACGGCCACAAGTTCAGCGTGTCCGGCGAGGGCGAGGGCGATGCCACCTACGGCAAGCTGACCCTGAAGTTCATCTGCACCACCGGCAAGCTGCCCGTGCCCTGGCCCACCCTCGTGACCACCCTGACCTACGGCGTGCAGTGCTTCAGCCGCTACCCCGACCACATGAAGCAGCACGACTTCTTCAAGTCCGCCATGCCCGAAGGCTACGTCCAGGAGCGCACCATCTTCTTCAAGGACGACGGCAACTACAAGACCCGCGCCGAGGTGAAGTTCGAGGGCGACACCCTGGTGAACCGCATCGAGCTGAAGGGCATCGACTTCAAGGAGGACGGCAACATCCTGGGGCACAAGCTGGAGTACAACTACAACAGCCACAACGTCTATATCATGGCCGACAAGCAGAAGAACGGCATCAAGGTGAACTTCAAGATCCGCCACAACATCGAGGACGGCAGCGTGCAGCTCGCCGACCACTACCAGCAGAACACCCCCATCGGCGACGGCCCCGTGCTGCTGCCCGACAACCACTACCTGAGCACCCAGTCCGCCCTGAGCAAAGACCCCAACGAGAAGCGCGATCACATGGTCCTGCTGGAGTTCGTGACCGCCGCCGGGATCACTCTCGGCATGGACGAGCTGTACAAGGGAGGGAGCGGCCCGCGGCTCGAGATGGCAGGATTGAGAAATGAGTCTGAGCAAGAACCTCTGCTGGGGGATACTCCAGGCTCTCGTGAGTGGGATATACTGGAAACAGAGGAACACTACAAATCTAGGTGGCGGAGCATAAGAATATTGTACCTGACCATGTTCCTGTCATCAGTTGGCTTCTCCGTGGTAATGATGTCAATTTGGCCCTACTTGCAGAAAATCGACCCCACCGCCGACACCTCTTTCCTCGGTTGGGTCATAGCCAGCTACAGCCTCGGGCAGATGGTTGCGAGCCCGATTTTCGGACTCTGGTCAAACTACAGGCCTCGAAAGGAACCATTAATCGTGTCAATACTGATCAGCGTCGCTGCAAATTGTTTATACGCCTACTTGCATATTCCCGCCAGTCACAACAAGTATTATATGTTAGTGGCCAGGGGTCTCCTCGGGATTGGGGCCGGGAACGTCGCGGTGGTGGAAAGTTACACCGCCGGTGCGACATCTCTGCAAGAGAGAACTAGCAGCATGGCTAATATTTCCATGTGCCAGGCCTTGGGATTCATATTGGGCCCCGTGTTCCAAACCTGCTTCACGTTTCTGGGTGAGAAGGGCGTCACCTGGGACGTCATCAAGCTTCAAATCAATATGTACACTACTCCTGTGCTTCTCTCCGCGTTCTTAGGTATCTTGAACATCATACTCATTCTGGCAATTTTGCGCGAGCACAGAGTTGACGATAGTGGCCGGCAATGCAAGTCTATCAACTTCGAAGAGGCGTCAACCGACGAGGCACAAGTGCCTCAGGGTAACATAGATCAAGTGGCAGTGGTTGCAATTAACGTACTCTTCTTCGTCACACTTTTCATTTTCGCTCTCTTCGAGACTATTATCACGCCCCTCACCATGGACATGTACGCTTGGACACAGGAGCAGGCCGTCCTCTACAACGGAATTATTCTCGCAGCCCTGGGAGTAGAGGCTGTGGTGATCTTTCTGGGCGTGAAACTGCTGAGCAAGAAAATAGGAGAACGAGCGATCCTTCTTGGCGGGCTGATAGTGGTGTGGGTGGGTTTCTTCATTCTCCTGCCCTGGGGCAACCAGTTCCCAAAGATCCAATGGGAAGACCTGCATAACAACTCTATTCCCAACACGACTTTCGGAGAGATCATAATCGGGTTATGGAAAAGCCCTATGGAAGACGATAACGAGCGACCTACCGGCTGTTCTATCGAGCAGGCTTGGTGTCTTTATACACCCGTAATCCACTTAGCTCAATTTCTGACGAGCGCCGTTTTAATCGGGCTGGGATACCCTGTGTGTAACCTGATGTCTTACACCCTGTACAGCAAGATACTGGGCCCGAAGCCCCAAGGGGTCTATATGGGATGGCTGACCGCCAGCGGCTCCGGCGCTGAAATCCTGGGACCGATGTTTATTTCTCAGGTCTACGCACATTGGGGTCCGCGGTGGGCCTTTAGTTTGGTCTGCGGGATTATTGTTTTGACAATAACATTATTGGGCGTAGTCTATAAGCGCCTGATCGCACTCTCCGTTCGCTACGGCAGAATCCAAGAGTGAG

3xFLAG-EGFP-CLN7-R153E

ATGGACTACAAGGACCACGACGGTGACTACAAGGACCACGACATCGACTACAAGGACGACGACGACAAGGGGCATGGCACCGGCAGCACCGGCAGCGAATTCGTGAGCAAGGGCGAGGAGCTGTTCACCGGGGTGGTGCCCATCCTGGTCGAGCTGGACGGCGACGTAAACGGCCACAAGTTCAGCGTGTCCGGCGAGGGCGAGGGCGATGCCACCTACGGCAAGCTGACCCTGAAGTTCATCTGCACCACCGGCAAGCTGCCCGTGCCCTGGCCCACCCTCGTGACCACCCTGACCTACGGCGTGCAGTGCTTCAGCCGCTACCCCGACCACATGAAGCAGCACGACTTCTTCAAGTCCGCCATGCCCGAAGGCTACGTCCAGGAGCGCACCATCTTCTTCAAGGACGACGGCAACTACAAGACCCGCGCCGAGGTGAAGTTCGAGGGCGACACCCTGGTGAACCGCATCGAGCTGAAGGGCATCGACTTCAAGGAGGACGGCAACATCCTGGGGCACAAGCTGGAGTACAACTACAACAGCCACAACGTCTATATCATGGCCGACAAGCAGAAGAACGGCATCAAGGTGAACTTCAAGATCCGCCACAACATCGAGGACGGCAGCGTGCAGCTCGCCGACCACTACCAGCAGAACACCCCCATCGGCGACGGCCCCGTGCTGCTGCCCGACAACCACTACCTGAGCACCCAGTCCGCCCTGAGCAAAGACCCCAACGAGAAGCGCGATCACATGGTCCTGCTGGAGTTCGTGACCGCCGCCGGGATCACTCTCGGCATGGACGAGCTGTACAAGGGAGGGAGCGGCCCGCGGCTCGAGATGGCAGGATTGAGAAATGAGTCTGAGCAAGAACCTCTGCTGGGGGATACTCCAGGCTCTCGTGAGTGGGATATACTGGAAACAGAGGAACACTACAAATCTAGGTGGCGGAGCATAAGAATATTGTACCTGACCATGTTCCTGTCATCAGTTGGCTTCTCCGTGGTAATGATGTCAATTTGGCCCTACTTGCAGAAAATCGACCCCACCGCCGACACCTCTTTCCTCGGTTGGGTCATAGCCAGCTACAGCCTCGGGCAGATGGTTGCGAGCCCGATTTTCGGACTCTGGTCAAACTACAGGCCTCGAAAGGAACCATTAATCGTGTCAATACTGATCAGCGTCGCTGCAAATTGTTTATACGCCTACTTGCATATTCCCGCCAGTCACAACAAGTATTATATGTTAGTGGCCAGGGGTCTCCTCGGGATTGGGGCCGGGAACGTCGCGGTGGTGGAAAGTTACACCGCCGGTGCGACATCTCTGCAAGAGAGAACTAGCAGCATGGCTAATATTTCCATGTGCCAGGCCTTGGGATTCATATTGGGCCCCGTGTTCCAAACCTGCTTCACGTTTCTGGGTGAGAAGGGCGTCACCTGGGACGTCATCAAGCTTCAAATCAATATGTACACTACTCCTGTGCTTCTCTCCGCGTTCTTAGGTATCTTGAACATCATACTCATTCTGGCAATTTTGCGCGAGCACAGAGTTGACGATAGTGGCCGGCAATGCAAGTCTATCAACTTCGAAGAGGCGTCAACCGACGAGGCACAAGTGCCTCAGGGTAACATAGATCAAGTGGCAGTGGTTGCAATTAACGTACTCTTCTTCGTCACACTTTTCATTTTCGCTCTCTTCGAGACTATTATCACGCCCCTCACCATGGACATGTACGCTTGGACACAGGAGCAGGCCGTCCTCTACAACGGAATTATTCTCGCAGCCCTGGGAGTAGAGGCTGTGGTGATCTTTCTGGGCGTGAAACTGCTGAGCAAGAAAATAGGAGAACGAGCGATCCTTCTTGGCGGGCTGATAGTGGTGTGGGTGGGTTTCTTCATTCTCCTGCCCTGGGGCAACCAGTTCCCAAAGATCCAATGGGAAGACCTGCATAACAACTCTATTCCCAACACGACTTTCGGAGAGATCATAATCGGGTTATGGAAAAGCCCTATGGAAGACGATAACGAGCGACCTACCGGCTGTTCTATCGAGCAGGCTTGGTGTCTTTATACACCCGTAATCCACTTAGCTCAATTTCTGACGAGCGCCGTTTTAATCGGGCTGGGATACCCTGTGTGTAACCTGATGTCTTACACCCTGTACAGCAAGATACTGGGCCCGAAGCCCCAAGGGGTCTATATGGGATGGCTGACCGCCAGCGGCTCCGGCGCTAGAATCCTGGGACCGATGTTTATTTCTCAGGTCTACGCACATTGGGGTCCGCGGTGGGCCTTTAGTTTGGTCTGCGGGATTATTGTTTTGACAATAACATTATTGGGCGTAGTCTATAAGCGCCTGATCGCACTCTCCGTTCGCTACGGCAGAATCCAAGAGTGAG

3xFLAG-EGFP-CLN7-R465E

ATGGACTACAAGGACCACGACGGTGACTACAAGGACCACGACATCGACTACAAGGACGACGACGACAAGGGGCATGGCACCGGCAGCACCGGCAGCGAATTCGTGAGCAAGGGCGAGGAGCTGTTCACCGGGGTGGTGCCCATCCTGGTCGAGCTGGACGGCGACGTAAACGGCCACAAGTTCAGCGTGTCCGGCGAGGGCGAGGGCGATGCCACCTACGGCAAGCTGACCCTGAAGTTCATCTGCACCACCGGCAAGCTGCCCGTGCCCTGGCCCACCCTCGTGACCACCCTGACCTACGGCGTGCAGTGCTTCAGCCGCTACCCCGACCACATGAAGCAGCACGACTTCTTCAAGTCCGCCATGCCCGAAGGCTACGTCCAGGAGCGCACCATCTTCTTCAAGGACGACGGCAACTACAAGACCCGCGCCGAGGTGAAGTTCGAGGGCGACACCCTGGTGAACCGCATCGAGCTGAAGGGCATCGACTTCAAGGAGGACGGCAACATCCTGGGGCACAAGCTGGAGTACAACTACAACAGCCACAACGTCTATATCATGGCCGACAAGCAGAAGAACGGCATCAAGGTGAACTTCAAGATCCGCCACAACATCGAGGACGGCAGCGTGCAGCTCGCCGACCACTACCAGCAGAACACCCCCATCGGCGACGGCCCCGTGCTGCTGCCCGACAACCACTACCTGAGCACCCAGTCCGCCCTGAGCAAAGACCCCAACGAGAAGCGCGATCACATGGTCCTGCTGGAGTTCGTGACCGCCGCCGGGATCACTCTCGGCATGGACGAGCTGTACAAGGGAGGGAGCGGCCCGCGGCTCGAGATGGCAGGATTGAGAAATGAGTCTGAGCAAGAACCTCTGCTGGGGGATACTCCAGGCTCTCGTGAGTGGGATATACTGGAAACAGAGGAACACTACAAATCTAGGTGGCGGAGCATAAGAATATTGTACCTGACCATGTTCCTGTCATCAGTTGGCTTCTCCGTGGTAATGATGTCAATTTGGCCCTACTTGCAGAAAATCGACCCCACCGCCGACACCTCTTTCCTCGGTTGGGTCATAGCCAGCTACAGCCTCGGGCAGATGGTTGCGAGCCCGATTTTCGGACTCTGGTCAAACTACAGGCCTCGAAAGGAACCATTAATCGTGTCAATACTGATCAGCGTCGCTGCAAATTGTTTATACGCCTACTTGCATATTCCCGCCAGTCACAACAAGTATTATATGTTAGTGGCCAGGGGTCTCCTCGGGATTGGGGCCGGGAACGTCGCGGTGGTGCGTAGTTACACCGCCGGTGCGACATCTCTGCAAGAGAGAACTAGCAGCATGGCTAATATTTCCATGTGCCAGGCCTTGGGATTCATATTGGGCCCCGTGTTCCAAACCTGCTTCACGTTTCTGGGTGAGAAGGGCGTCACCTGGGACGTCATCAAGCTTCAAATCAATATGTACACTACTCCTGTGCTTCTCTCCGCGTTCTTAGGTATCTTGAACATCATACTCATTCTGGCAATTTTGCGCGAGCACAGAGTTGACGATAGTGGCCGGCAATGCAAGTCTATCAACTTCGAAGAGGCGTCAACCGACGAGGCACAAGTGCCTCAGGGTAACATAGATCAAGTGGCAGTGGTTGCAATTAACGTACTCTTCTTCGTCACACTTTTCATTTTCGCTCTCTTCGAGACTATTATCACGCCCCTCACCATGGACATGTACGCTTGGACACAGGAGCAGGCCGTCCTCTACAACGGAATTATTCTCGCAGCCCTGGGAGTAGAGGCTGTGGTGATCTTTCTGGGCGTGAAACTGCTGAGCAAGAAAATAGGAGAACGAGCGATCCTTCTTGGCGGGCTGATAGTGGTGTGGGTGGGTTTCTTCATTCTCCTGCCCTGGGGCAACCAGTTCCCAAAGATCCAATGGGAAGACCTGCATAACAACTCTATTCCCAACACGACTTTCGGAGAGATCATAATCGGGTTATGGAAAAGCCCTATGGAAGACGATAACGAGCGACCTACCGGCTGTTCTATCGAGCAGGCTTGGTGTCTTTATACACCCGTAATCCACTTAGCTCAATTTCTGACGAGCGCCGTTTTAATCGGGCTGGGATACCCTGTGTGTAACCTGATGTCTTACACCCTGTACAGCAAGATACTGGGCCCGAAGCCCCAAGGGGTCTATATGGGATGGCTGACCGCCAGCGGCTCCGGCGCTGAAATCCTGGGACCGATGTTTATTTCTCAGGTCTACGCACATTGGGGTCCGCGGTGGGCCTTTAGTTTGGTCTGCGGGATTATTGTTTTGACAATAACATTATTGGGCGTAGTCTATAAGCGCCTGATCGCACTCTCCGTTCGCTACGGCAGAATCCAAGAGTGAG

For protein purification

CLN5 WT-6xHIS

ATGGCGCAGGAGGTAGACACGGCACAGGGCGCCGAGATGCGGCGGGGCGCGGGCGCGGCTCGGGGACGCGCTTCCTGGTGCTGGGCCCTGGCGCTGCTTTGGCTCGCGGTGGTTCCGGGCTGGTCCCGGGTCTCGGGCATCCCCTCCCGGCGCCACTGGCCGGTGCCCTACAAGCGCTTTGACTTCCGTCCAAAACCTGATCCTTATTGTCAAGCTAAGTATACTTTCTGTCCAACTGGCTCACCTATCCCAGTTATGGAGGGTGATGATGACATTGAAGTTTTTCGATTACAAGCCCCAGTATGGGAATTTAAATATGGAGACCTCCTGGGACACTTGAAAATTATGCATGATGCCATTGGATTCAGAAGTACATTAACTGGCAAGAACTACACAATGGAATGGTATGAACTTTTCCAACTTGGCAACTGTACATTTCCCCATCTCCGACCTGAAATGGATGCCCCTTTCTGGTGTAATCAAGGCGCTGCCTGCTTTTTTGAGGGAATTGATGATGTTCACTGGAAGGAAAATGGGACATTAGTTCAAGTAGCAACTATATCAGGAAACATGTTCAACCAAATGGCAAAGTGGGTGAAACAGGACAATGAAACAGGAATTTATTATGAGACATGGAATGTAAAAGCCAGCCCAGAAAAGGGGGCAGAGACATGGTTTGATTCCTACGACTGTTCCAAATTTGTGTTAAGGACCTTTAACAAGTTGGCTGAATTTGGAGCAGAGTTCAAGAACATAGAAACCAACTATACAAGAATATTTCTTTACAGTGGAGAACCTACTTATCTGGGAAATGAAACATCTGTTTTTGGGCCAACAGGAAACAAGACTCTTGGTTTAGCCATAAAAAGATTTTATTACCCCTTCAAACCACATTTGCCAACTAAAGAATTTCTGTTGAGTCTCTTGCAAATTTTTGATGCAGTGATTGTGCACAAACAGTTCTATTTGTTTTATAATTTTGAATATTGGTTTTTACCTATGAAATTCCCTTTTATTAAAATAACATATGAAGAAATCCCTTTACCTATCAGAAACAAAACACTCTCTGGTTTAGGAGGTGGAGGTAGTCATCATCACCATCACCACTAG

For *Xenopus* oocyte injections

3xFLAG-CLN7-LL13/14AA (in pTwist cDNA 3.1)

ATGGCAGACTACAAGGATCATGACGGCGACTATAAAGATCACGATATAGATTATAAAGATGATGATGATAAGGGATCAGGCTCCGGAGGATTACGCAACGAGTCAGAACAGGAGCCCGCCGCAGGAGATACACCTGGATCTCGGGAATGGGACATTCTGGAAACTGAAGAACACTATAAATCTAGGTGGAGGAGCATTAGAATACTGTACCTGACTATGTTCTTAAGCTCTGTCGGTTTCAGTGTGGTGATGATGAGCATCTGGCCTTACCTCCAAAAGATTGACCCAACTGCTGACACTTCTTTTCTGGGGTGGGTAATAGCGTCTTATTCTCTAGGCCAGATGGTGGCCAGCCCTATTTTTGGACTCTGGTCAAATTATCGACCAAGAAAGGAACCTCTTATCGTGTCGATCTTGATCAGCGTTGCGGCAAATTGCCTTTACGCTTACCTCCATATTCCCGCATCTCACAACAAGTACTATATGCTTGTTGCCAGAGGCCTGCTTGGGATTGGGGCCGGCAACGTTGCCGTTGTCAGGTCCTATACAGCGGGGGCAACCAGCCTCCAAGAACGGACTTCGTCTATGGCAAACATTAGTATGTGTCAGGCCTTAGGCTTTATATTAGGACCAGTATTTCAGACCTGCTTCACATTCCTGGGTGAGAAGGGAGTTACATGGGATGTAATCAAACTTCAGATCAATATGTACACCACACCTGTACTCTTGAGTGCATTTCTTGGCATCCTGAACATTATCTTGATCCTGGCAATCTTGCGCGAACACAGGGTTGACGACTCTGGCCGTCAGTGCAAATCAATAAATTTTGAGGAGGCTAGTACTGACGAGGCACAGGTGCCACAAGGTAATATCGATCAGGTGGCTGTGGTCGCAATCAACGTTCTTTTTTTCGTCACTCTCTTCATTTTCGCACTTTTTGAAACGATCATTACCCCTCTGACCATGGACATGTACGCATGGACCCAGGAGCAGGCTGTACTCTACAATGGTATAATTTTAGCCGCTCTAGGCGTTGAGGCAGTGGTCATATTTCTGGGAGTAAAACTGCTATCCAAGAAAATAGGTGAACGAGCTATTCTGTTGGGTGGGCTAATTGTGGTGTGGGTTGGTTTCTTTATTTTGTTACCATGGGGGAATCAATTTCCGAAAATACAATGGGAGGATCTGCATAATAACAGTATACCCAACACAACGTTTGGGGAAATTATTATCGGCCTATGGAAGAGTCCCATGGAAGATGATAACGAGAGACCTACAGGGTGCTCCATTGAGCAGGCTTGGTGTCTTTATACGCCGGTCATTCACTTGGCCCAATTTCTTACTTCCGCTGTCCTGATTGGTCTAGGTTATCCAGTCTGTAATCTTATGAGCTATACATTGTACTCCAAAATTCTGGGACCAAAACCACAAGGAGTTTATATGGGGTGGTTGACCGCTTCCGGATCAGGAGCCCGCATCCTCGGACCCATGTTCATCAGTCAGGTGTACGCCCATTGGGGTCCACGTTGGGCTTTCTCACTCGTATGTGGAATCATCGTTCTGACAATTACACTGCTGGGGGTGGTGTATAAGAGGTTAATAGCTTTGAGCGTGAGATACGGAAGAATACAGGAGTAAAACCAGCCTCAAGAACACCCGAATGGAGTCTCTAAGCTACATAATACCAACTTACACTTTACAAAATGTTGTCCCCCAAAATGTAG

3xFLAG-MFSD1-LL11/12AA (in pTwist cDNA 3.1)

ATGGAGGATTACAAGGATCATGATGGGGACTATAAGGACCATGATATAGATTATAAAGATGATGACGACAAAGGCTCAGGAAGTGGTGAGGAAGACGAGGAAGCTCGTGCCGCCGCCGCTGGCGGGCCCGACGAAGCAGACCGAGGTGCTCCAGCGGCTCCTGGAGCTTTGCCTGCATTGTGTGACCCTTCACGGCTCGCCCATAGATTATTGGTCCTACTGCTTATGTGCTTTCTTGGATTTGGTTCTTATTTCTGCTATGATAACCCAGCTGCACTGCAGACTCAGGTAAAGCGCGATATGCAAGTTAATACCACGAAGTTCATGTTGTTATACGCCTGGTACTCATGGCCGAACGTTGTGTTATGCTTTTTTGGCGGTTTTCTAATTGACAGGGTGTTCGGAATAAGATGGGGCACAATCATATTCTCTTGTTTTGTTTGCATTGGACAGGTGGTTTTTGCACTTGGGGGTATTTTCAATGCTTTTTGGCTGATGGAATTCGGAAGGTTCGTATTCGGGATTGGAGGAGAGAGCCTGGCAGTTGCACAGAATACATATGCTGTGAGCTGGTTCAAGGGAAAGGAGCTCAATTTGGTTTTTGGGTTGCAGCTGTCTATGGCCAGAATCGGGTCCACAGTAAACATGAATCTGATGGGGTGGCTGTACAGTAAAATCGAGGCGCTGCTTGGTAGTGCAGGACATACAACCCTTGGCATTACCCTGATGATAGGAGGGATCACTTGCATCCTCTCCTTGATCTGTGCTCTTGCACTGGCCTATCTCGATCAGCGAGCAGAAAGAATACTGCACAAAGAACAGGGTAAGACCGGAGAGGTCATCAAATTAACAGATGTGAAGGACTTCAGTCTTCCTCTATGGCTAATTTTCATTATTTGCGTTTGCTACTACGTCGCTGTCTTTCCCTTTATTGGCCTAGGGAAAGTGTTTTTTACTGAAAAATTCGGCTTTTCTTCACAAGCAGCTTCCGCCATCAATAGCGTAGTGTACGTCATCAGCGCCCCAATGTCTCCTGTGTTTGGTTTGTTAGTGGATAAAACCGGCAAGAACATCATCTGGGTTTTGTGTGCAGTCGCTGCAACACTGGTGTCCCACATGATGCTGGCATTCACGATGTGGAACCCCTGGATTGCCATGTGTCTCCTCGGCCTGTCTTATAGCCTGCTTGCGTGTGCTCTGTGGCCAATGGTGGCTTTTGTAGTGCCAGAACACCAGCTAGGTACTGCCTATGGATTCATGCAATCAATACAGAATCTTGGGCTGGCCATTATTTCCATTATAGCTGGAATGATTCTCGATAGCCGCGGATATCTCTTTTTAGAAGTTTTTTTTATAGCATGTGTCAGTCTGTCCCTTTTATCTGTAGTGCTGCTCTACTTGGTTAACCGTGCACAAGGCGGAAACCTTAATTACTCGGCCAGGCAACGGGAAGAGATCAAATTCAGTCACACTGAGTAA

3xFLAG-CLN7-LL13/14AA-R153E (in pTwist cDNA 3.1)

ATGGCAGACTACAAGGATCATGACGGCGACTATAAAGATCACGATATAGATTATAAAGATGATGATGATAAGGGATCAGGCTCCGGAGGATTACGCAACGAGTCAGAACAGGAGCCCGCCGCAGGAGATACACCTGGATCTCGGGAATGGGACATTCTGGAAACTGAAGAACACTATAAATCTAGGTGGAGGAGCATTAGAATACTGTACCTGACTATGTTCTTAAGCTCTGTCGGTTTCAGTGTGGTGATGATGAGCATCTGGCCTTACCTCCAAAAGATTGACCCAACTGCTGACACTTCTTTTCTGGGGTGGGTAATAGCGTCTTATTCTCTAGGCCAGATGGTGGCCAGCCCTATTTTTGGACTCTGGTCAAATTATCGACCAAGAAAGGAACCTCTTATCGTGTCGATCTTGATCAGCGTTGCGGCAAATTGCCTTTACGCTTACCTCCATATTCCCGCATCTCACAACAAGTACTATATGCTTGTTGCCAGAGGCCTGCTTGGGATTGGGGCCGGCAACGTTGCCGTTGTCGAATCCTATACAGCGGGGGCAACCAGCCTCCAAGAACGGACTTCGTCTATGGCAAACATTAGTATGTGTCAGGCCTTAGGCTTTATATTAGGACCAGTATTTCAGACCTGCTTCACATTCCTGGGTGAGAAGGGAGTTACATGGGATGTAATCAAACTTCAGATCAATATGTACACCACACCTGTACTCTTGAGTGCATTTCTTGGCATCCTGAACATTATCTTGATCCTGGCAATCTTGCGCGAACACAGGGTTGACGACTCTGGCCGTCAGTGCAAATCAATAAATTTTGAGGAGGCTAGTACTGACGAGGCACAGGTGCCACAAGGTAATATCGATCAGGTGGCTGTGGTCGCAATCAACGTTCTTTTTTTCGTCACTCTCTTCATTTTCGCACTTTTTGAAACGATCATTACCCCTCTGACCATGGACATGTACGCATGGACCCAGGAGCAGGCTGTACTCTACAATGGTATAATTTTAGCCGCTCTAGGCGTTGAGGCAGTGGTCATATTTCTGGGAGTAAAACTGCTATCCAAGAAAATAGGTGAACGAGCTATTCTGTTGGGTGGGCTAATTGTGGTGTGGGTTGGTTTCTTTATTTTGTTACCATGGGGGAATCAATTTCCGAAAATACAATGGGAGGATCTGCATAATAACAGTATACCCAACACAACGTTTGGGGAAATTATTATCGGCCTATGGAAGAGTCCCATGGAAGATGATAACGAGAGACCTACAGGGTGCTCCATTGAGCAGGCTTGGTGTCTTTATACGCCGGTCATTCACTTGGCCCAATTTCTTACTTCCGCTGTCCTGATTGGTCTAGGTTATCCAGTCTGTAATCTTATGAGCTATACATTGTACTCCAAAATTCTGGGACCAAAACCACAAGGAGTTTATATGGGGTGGTTGACCGCTTCCGGATCAGGAGCCCGCATCCTCGGACCCATGTTCATCAGTCAGGTGTACGCCCATTGGGGTCCACGTTGGGCTTTCTCACTCGTATGTGGAATCATCGTTCTGACAATTACACTGCTGGGGGTGGTGTATAAGAGGTTAATAGCTTTGAGCGTGAGATACGGAAGAATACAGGAGTAA

### Cell culture

All HEK293T cell lines were maintained in Dulbecco’s modified Eagle’s medium (DMEM; Gibco) supplemented with 10% heat-inactivated fetal bovine serum (FBS; Thermo Fisher Scientific, and penicillin/streptomycin (Thermo Fisher Scientific).

### Generation of knockout cell lines

MFSD8 (CLN7) knockout HEK293T cells were generated following the Synthego Gene Knockout Kit v.2 protocol using the following mixed guide sgRNA sequences: UUAGACCAUAAACCAAAUAU; CUGAUACAAGUUUUUUGGGC and GAGAUAUGCAUAGAGGCAGU. In short, synthetic sgRNAs were rehydrated to 100 µM in 1× TE buffer and diluted to 30 µM in nuclease-free water. A combined 180-pmol sgRNA and 20-pmol Cas9 2NLS (20 µM; Integrated DNA Technologies) was added to 25 µl with Nucleofector Solution (Lonza; Nucleofector Solution to supplement at 4.5:1) and incubated at room temperature for 10 min. Concurrently, HEK293Ts were washed with PBS, detached using trypsin-EDTA (Thermo Fisher Scientific), neutralized in two volumes of growth medium, pelleted at 250g for 5 min and counted to determine their density. Cells were resuspended in Nucleofector Solution at 3 × 10 cells per µl, and a suspension of 150,000 cells in 5 µl was added to the newly formed ribonucleoprotein complexes. The 30-µl reaction was transferred to a Lonza Nucleocuvette strip and electroporated on a 4D-Nucleofector X unit using the CM-130 program code. Following electroporation, the cells were resuspended in 70 µl of pre-warmed growth medium and divided equally between two 24-well plates containing 1 ml of growth medium per well, and the medium was replaced after 24 h. At 72 h after nucleofection, genomic DNA was isolated from the first plate and the sgRNA target sites were sequenced after PCR amplification to determine bulk editing efficiency. Single-cell populations were obtained from the second plate using limiting dilution, and the sgRNA target sites were sequenced after PCR amplification. Finally, genetic knockouts were confirmed using Synthego ICE CRISPR analysis, an insertion and deletion deconvolution web-based tool (https://synthego.com).

### Immunoblotting

Lysates were resolved by SDS-PAGE (Thermo Fisher Scientific) at 80 V and transferred to low-fluorescence PVDF membranes (LI-COR Biosciences, Lincoln, NE) for 2 h at 40 V. Membranes were blocked for 1 h at room temperature in 5% BSA in TBST and then incubated overnight at 4 °C with the primary antibodies described above. Membranes were washed three times with TBST (5 min per wash) and incubated for 1 h at room temperature with IRDye-conjugated secondary antibodies (LI-COR Biosciences) diluted 1:15000 in the same buffer. Following three additional TBST washes, membranes were imaged on a ChemiDoc MP imaging system (Bio-Rad) using the far-red and near-infrared channels, and band intensities were quantified in Image Lab (Bio-Rad)

### Virus production

HEK293T packaging cells were grown to 40–60% confluency and cotransfected with the appropriate lentiviral or retroviral packaging plasmid, the VSV-G pseudotyping plasmid, and the transfer vector at a mass ratio of 9:1.5:10 using X-tremeGENE 9 transfection reagent (Roche). 24 hours post-transfection, the medium was exchanged for DMEM containing 30% FBS and penicillin/streptomycin. Virus-containing supernatant was harvested at 48 h (first collection) and 96 h (second collection), cleared of cellular debris by centrifugation. The virus was frozen before use.

### Virus transduction

Cells were seeded at 2 × 10□ per well in six-well plates in DMEM supplemented with polybrene (8 μg/ml) and 300 μl of virus-containing medium. Cells were left with virus for 16 h before the medium was replaced with fresh culture medium containing the relevant selection antibiotic. Selection was maintained for at least 72 h until all control cells died.

### Immunofluorescence (IF) analysis

A total of 2x104 to 5x104 cells were plated on Poly D-Lysine (0.1 mg/mL) glass coverslips and fixed with 4% paraformaldehyde. The cells were then permeabilized with 0.1x Saponin for 10 min at room temperature (RT) and blocked with 5% bovine serum albumin (BSA) in PBS for 1 h at RT. This was followed by an overnight incubation at 4°C with primary antibodies diluted in 1% BSA. Secondary antibodies (Alexa Fluor) were applied in 1% BSA for 2 h at RT. To stain the nucleus, 1:1000 Hoechst 33342 was used. Images were acquired using the Airyscan2 LSM980 microscope.

### Lipid extraction

Lipids were extracted following a previously described protocol. The lipid extraction buffer (LEB) was chloroform:methanol (2:1, v/v) containing 750 ng/mL SPLASH LIPIDOMIX isotopically labeled internal standards (Avanti). Samples in 1 mL of LEB were vortexed for 1 h at 4 °C. For dried blood spot (DBS) samples, the paper piece was removed from the tube with metal forceps. Then, 200 μL of 0.9% NaCl was added, and vortexing continued for another 10 min at 4 °C. After centrifugation at 3,000g for 5 min at 4 °C, 600 μL of the lower chloroform phase was collected, dried in a SpeedVac vacuum concentrator at room temperature, and stored at −80 °C. Dried extracts were redissolved in 50 μL (30 μL for oocyte experiments) acetonitrile:isopropanol:water (13:6:1, v/v/v) by vortexing for 10 min at 4 °C and centrifuged at 20,000g for 15 min at 4 °C. The supernatant was transferred to glass LC/MS vials.

### GPG Supplementation

Cells were plated in 12 well Poly-L-Lysine coated plates and cultured in complete medium DMEM with 10% FBS and 5% P/S. GPG stock concentration of 100 mM was diluted 1:1000 in complete medium to generate 100 µM GPG solution. This solution was used to supplement cells. Supplementation was conducted for 5 hours, then the media were aspirated, cells were washed with PBS and then placed in 200ul of 80% MeOH and extracted following typical lipidomics preparation.

### Recombinant CLN5 protein purification

Human CLN5 was cloned into a pRK5 plasmid with a C-terminal 6xHis tag. Expi293F cells grown in a 1/3 Expi media and 2/3 Freestyle293 media combination were transfected with plasmids at a density of 3x10^6^ cells/mL and cultured in a shaking incubator at 37°C and 8% CO2. Fresh Expi at 1/10 of total culture volume was incubated with DNA at the ratio of 0.5 ug DNA for every 1mL of culture to transfect. Then PEI STAR at the ratio of 5x the mass of DNA was mixed into the tube and incubated for 15 mins and added to cells, the culture was immediately boosted with final culture concentration of 22mM glucose and 3mM valproic acid.

Purification was performed using AKTA pure FPLC, initial his-tagged nickel affinity purification was performed with HisTrap™ HP His column in NiA buffer Tris pH 9 50mM, NaCl 150mM, β-ME 5mM, and imidazole 20mM. NiB buffer Tris pH 9 50mM, NaCl 150mM, β-ME 5mM, and imidazole 1M. Anion exchange was conducted using HiTrap Q hp 5mL exchange chromatography column, this was performed using QA buffer Tris pH 9 50mM and β-ME 5mM as well as QB buffer Tris pH 7.5 50mM, NaCl 1M, and β-ME 5mM. Finally, size exclusion chromatography was performed using Superdex 200 Increase Sec Column 10/300 GL, using SEC buffer MOPS 50mM and NaCl 150mM.

### Recombinant CLN5-WT supplementation

Cells were plated in 12 well Poly-L-Lysine coated plates, and cultured in complete medium DMEM with 10% FBS and 5% P/S. Cells were supplemented with 125nM of rCLN5 for 16 hrs prior to harvest. Cells were aspirated, washed with PBS, and then placed in 200ul of 80% MeOH and extracted following typical lipidomics preparation.

### E64 Treatment

Cells were plated in 12 well Poly-L-Lysine coated plates, and cultured in complete medium DMEM with 10% FBS and 5% P/S. Cells were treated with 50µM E64 on day one and day two harvested on day 3. Cells were aspirated, washed with PBS, and then placed in 200ul of 80% MeOH and extracted following lipidomics preparation.

### Lysosome immunopurification (LysoIP)

LysoIP was performed as described^32^ according to our published protocol^53^. Briefly, HEK293T stably expressing TMEM192-3×HA (LysoTag) were grown to ∼90% confluence in a 15 cm dishes per replicate, rinsed in KPBS (136 mM KCl, 10 mM KH₂PO₄, pH 7.25), scraped into KPBS, and homogenized with 25 strokes using a dounce tissue homogenizer. Homogenates were cleared at 1,000 × g for 2 min at 4 °C and the supernatant incubated with 100μL anti-HA magnetic beads for 3 min at 4 °C with gentle rotation. Beads were washed 3× in KPBS and processed immediately for lipidomics. All steps were carried out on ice or at 4 °C. Untagged cells for each of the genotypes were processed in parallel as a background control. Figure 1 LysoIP KPBS washing solutions contained 0.5% BSA to reduce lipid background.

### Whole cell and lysosomal lysate enzymatic assays

d5-*S,S*-LPG was dried from stock in a vacuum concentrator (SpeedVac), resuspended in 20 μL of ethanol, and dispersed by water-bath sonication. The substrate was then diluted into the reaction master mix (minimum volume 1 mL) to a final concentration of 10 μM, giving a final ethanol content of ≤2% (v/v), identical across all conditions within an experiment. Reactions were carried out in sodium acetate/acetic acid buffer (50 mM sodium acetate/acetic acid, 150 mM NaCl, pH 5.0).

Substrate master mix was combined with either 1 μg of whole-cell lysate, or 0.25 μg of lysosomal lysate in a final volume of 100 μL and incubated for 10 min at 37 °C. Lysosomal material was obtained by rapid immunoprecipitation of HA-tagged lysosomes on anti-HA magnetic beads (LysoIP), followed by hypotonic lysis of the bead-bound lysosomes in water.

Reactions were quenched with 2:1 chloroform:methanol and processed according to the lipid extraction protocol described above.

### *Xenopus* laevis oocytes transport assay

The human MFSD8 (CLN7) and MFSD1 coding sequence were codon-optimized for *Xenopus* expression and synthesized into the pTwist cDNA 3.1 backbone. To prevent lysosomal delivery and retain the transporter at the oocyte plasma membrane, the N-terminal dileucine sorting motif was disrupted by substituting both leucines with alanine (LL13/14AA for CLN7 and LL11/12AA for MFSD1). Plasmid DNA was linearized downstream of the insert with NotI and used as template for in vitro transcription with the mMACHINE kit (Thermo Scientific, AM1344). Oocytes were injected with 50 nL of cRNA at 1 μg/μL (50 ng per oocyte). Injected oocytes were maintained in 24-well plates at 17–18 °C for 3–4 days before transport assays, in modified Leibovitz’s L-15 prepared per liter from 7.4 g L-15 powder (Sigma, L4386), 3.574 g HEPES, and 100 mg gentamicin sulfate (Sigma, G-1264), adjusted to pH 7.4 with NaOH.

Unless otherwise indicated, assays were performed at room temperature in ND96 buffer (96 mM NaCl, 2 mM KCl, 1.8 mM CaCl₂, 1 mM MgCl₂, 10 mM HEPES, pH 7.4). For assays at pH 5, sodium acetate was used instead of HEPES. Oocytes were incubated in ND96 containing the indicated substrate, prepared as a premixed stock at the final concentration specified in the figure legends, for 10 min. Reactions were quenched by placing the plate on ice and transferring oocytes into ice-cold ND96. Oocytes were then washed once in ice-cold ND96 containing 0.5% (w/v) fatty acid–free BSA to strip substrate adsorbed to the plasma membrane, followed by two washes in ice-cold ND96 alone. Each oocyte was transferred to 100 μL of 80% methanol and lysed by trituration with a 200 μL pipette tip, then processed for lipid extraction as described above.

### LysoIP-isolated lysosome uptake assay

Lysosomes were immunopurified from 35 × 10□ cells as described above. Bead-bound lysosomes were resuspended in 100 μL PBS containing d5-LPG at the indicated concentrations, pre-complexed with fatty acid–free BSA at a 1:1 molar ratio, and incubated for 20 min at 37 °C. Uptake was quenched by transferring samples to 4 °C and adding ice-cold 0.5% (w/v) BSA in PBS. Lysosomes were then washed twice with ice-cold 0.5% BSA in PBS to remove surface-associated substrate, followed by a single wash in ice-cold PBS alone. Lipids were extracted by addition of chloroform:methanol (2:1, v/v) and processed as described above, and relevant lipid species were quantified by LC-MS.

### Schrodinger Docking

The structure of CLN7 (Uniprot: Q8NHS3) was predicted using AlphaFold 3. AlphaFold predicted the protein in the lumenal facing confirmation, the predicted structure was loaded into Maestro software (Schrödinger Release 2026-2). Protein was prepared for docking using the protein preparation wizard to add hydrogens, create disulfide bonds, and assign bond orders. Because the model was generated computationally, no crystallographic waters were present, and no side chains were missing. Ionization and tautomeric states were generated at pH 5 +/- 0.5 to reflect the lysosomal lumen. The structure was subjected to restrained minimization with the OPLS4 force field to an RMSD of 0.30 Å. The receptor grid was generated centroid of the selected residues and A157, corresponding to a known patient mutation in the central cavity of CLN7, this was generated without the ligand and was set to dock ligands with a length of 20 Å. A Glycerophosphoglycerol with S’S steriochemistry was generated as a proxy for the head group of LPG. The S’S GPG 2D structure was drawn in ChemDraw and added into Schrodinger where the stereochemistry was adjusted to S’S. For docking the GPG into CLN7, the standard precision (SP) docking mode of Glide was used under the following parameters: flexible ligand sampling, add Epik state penalties to docking score, default van der Waals radii scaling, and perform post-docking minimization, retaining 15 poses per ligand for minimization and writing 5 poses per ligand. Docked poses were displayed using UCSF ChimeraX.

### Oocyte Imaging

Oocytes were taken post mRNA injection and placed in a flat bottom 96 well, oocytes were then fixed with 4% PFA in ND-96 and incubated at RT for 15 mins, they were then washed 3x with ND-P6 and then permeabilized with .1% Trion X-100 in ND-96 for 15 mins and then blocked with 5% horse serum in ND-96 for 1 hour at room temperature. The oocytes were then incubated in primary 1:500 FLAG M2 monoclonal antibody with 5% horse serum in ND-96 overnight at 4°C. The oocytes were then washed 3x with ND-96 and placed in secondary 1:1000 with 1% horse serum in ND-96 and incubated for 1hr at RT. Finally, the oocytes were washed with 3x ND-96 and placed in 8 well high wall imaging slides coated with Poly-D-Lysine. Imaging was conducted using LSM-980 using a 10x lens.

### iPSC differentiation protocol

WTC11 human induced pluripotent stem cells (iPSCs) expressing NGN2 under a doxycycline-inducible system at the AAVS1 safe harbor locus were used. All IPSC culturing was conducted following the ethical guidelines of the Stem Cell Research Oversight (SCRO) (SCRO-845). IPSCs were maintained in StemFlex Medium (Thermo Fisher Scientific) on plates coated with rhLaminin (Thermo Fisher Scientific), diluted in 1x DPBS to a final concentration of 2.5 μg/ml. Differentiation was performed by detaching IPSC cells using ReLeSR™ (StemCell Technologies), N2 Pre-Differentiation Medium containing Knockout DMEM/F12 (Thermo Fisher Scientific), 1x MEM Non-Essential Amino Acids (Sigma), 1x N2 Supplement (Thermo Fisher Scientific), 10 ng/ml NT-3 (PeproTech), 10 ng/ml BDNF (PeproTech), 1 μg/ml Mouse Laminin (Thermo Fisher Scientific), 10 nM Thiazovivin (ROCK inhibitor) (Selleck Chemicals) and 2 μg/ml doxycycline hydrochloride to induce NGN2 expression. These cells were seeded into 6 well plate coated in rhLaminin at 1.5x10 cells per well and cultured in 2 ml of N2 Pre-Differentiation Medium for three days, on day 2 full media change was conducted using N2 Pre-Differentiation Medium with no rock inhibitor. Three days after were then dissociated into single cell suspension using accutase and resuspended in neuronal differentiation medium. Neuronal differentiation medium is made of a 1:1 mixture of DMEM/F12 (Thermo Fisher Scientific) and Neurobasal-A (Thermo Fisher Scientific) as the base, supplemented with 1x MEM Non-Essential Amino Acids, 0.5x GlutaMAX (Thermo Fisher Scientific), 0.5x N2 Supplement, 0.5x B27 Supplement (Thermo Fisher Scientific), 10 ng/ml NT-3, 10 ng/ml BDNF, 1 μg/ml Mouse Laminin, and 2 μg/ml doxycycline hydrochloride. Cells were seeded onto plates coated in Poly-D-Lysine, on day 7 half the medium was replaced with fresh Classic Neuronal Medium without doxycycline, half media change was conducted on day 14 and cells were harvested on day 21 for subsequent experimentation.

### IPSC LysoTag

Six-well plates were coated with rhLaminin (Thermo Fisher Scientific), diluted in 1x DPBS to a final concentration of 2.5 μg/ml. for 1 h to overnight. Healthy induced pluripotent stem cells (iPSCs) were dissociated with ReLeSR and seeded at 1.5 × 10 cells per well in 1.5 mL of StemFelx supplemented with a ROCK inhibitor (10 µM). Cells were allowed to attach for 1–2 h. For each well, 2 µg of total plasmid DNA (PiggyBac donor plasmid expressing TMEM192-3XHA and EF1α transposase plasmid at a 2:1 mass ratio) was added to 250 µL of room-temperature Opti-MEM, followed by 5 µL of Lipofectamine Stem. The mixture was incubated for 30 min at room temperature. The transfection mixture was added dropwise, and the plate was gently swirled immediately after each well received the mixture. At 24 h after transfection, the medium was replaced with StemFlex supplemented with a ROCK inhibitor. At 48 h, the medium was replaced with StemFlex without the inhibitor. Puromycin selection was initiated 2–3 days after transfection, depending on cell recovery.

### Targeted LC/MS lipidomics and analysis

A set of the Targeted LC/MS lipidomics was carried out as described previously^47,54^. Chromatography used a 1290 Infinity II HPLC (Agilent Technologies) with an Agilent RRHD Eclipse Plus C18 column (2.1 × 100 mm, 1.8 μm) and a C18 guard column (2.1 mm, 1.8 μm; Agilent Technologies). Solvent A was water:acetonitrile (60:40, v/v) and solvent B was isopropanol:acetonitrile (90:10, v/v), both containing 10 mM ammonium formate and 0.1% (v/v) formic acid. The flow rate was 0.4 mL/min. The gradient was 15% B from 0 to 3 min, 70% B from 3 to 14 min, 75% B from 14 to 15 min, 100% B from 15 to 15.2 min and 15% B from 15.2 to 16 min, followed by a 2 min post-time at 15% B. Detection used an Ultivo triple-quadrupole (QQQ) mass spectrometer (Agilent Technologies) with Agilent Jet Stream (AJS) electrospray ionization. Lipids were measured by multiple reaction monitoring (MRM), using transitions designed for each lipid class.

Some samples were analyzed on an Agilent 6495D triple-quadrupole mass spectrometer. For these runs, solvent A was water:acetonitrile:isopropanol (5:3:2, v/v/v) and solvent B was water:acetonitrile:isopropanol (1:9:90, v/v/v), both containing 10 mM ammonium formate. The flow rate was 0.4 mL/min with a maximum pressure limit of 1300 bar. The gradient began at 15% B and was ramped to 50% B over 2.5 min, stepped to 57% B at 2.6 min and ramped to 70% B at 9 min, stepped to 93% B at 9.1 min and ramped to 96% B at 11 min, then stepped to 100% B at 11.1 min and held until 12 min. The column was returned to 15% B at 12.2 min and re-equilibrated until 16 min.

Peak annotations were first reviewed in MassHunter Qualitative Analysis (Agilent Technologies). Each lipid’s retention time was checked against previous and concurrently acquired datasets, against lipid standards run routinely in our lab, and against the other lipids in the same dataset. Lipids, including BMPs, PGs, LPGs and PCs, were first integrated manually in MassHunter QQQ Quantitative Analysis (Quant-My-Way; Agilent Technologies) then using automated scripts for routine analysis. BMPs were quantified with the [M+NH_4_]^+^ to [MG−H_2_O+H]^+^ transition. PGs were quantified with the [M+NH_4_]^+^ to [DG−H_2_O+H]^+^ transition. LPGs were quantified with the [M−H]^−^ to [FA−H]^−^ transition. PCs were quantified with the [M+H]^+^ to [PCho+H]^+^ transition. Target lipids and normalizers were kept only if their signal-to-noise ratio was ≥ 3 and they were linear (R² ≥ 0.90) across a dilution series of pooled quality control samples. Peak areas were normalized to Internal standard (unless specified otherwise). Fold changes (FC) were calculated for each sample relative to the mean of the control group.

### Untargeted LC/MS lipidomics

Untargeted LC/MS lipidomics was conducted as previously described^47,54^. Liquid chromatography was conducted on a Vanquish HPLC system (Thermo Fisher Scientific) equipped with an Ascentis Express C18 150 × 2.1 mm column (Millipore Sigma, cat. no. 53825-U) and a 5 × 2.1 mm guard assembly (Sigma-Aldrich, cat. no. 53500-U, cat. no. 50542-U). Mobile phase A consisted of 6:4 water:acetonitrile (v/v) with 10 mM ammonium formate and 0.1% formic acid (v/v). Mobile phase B consisted of 9:1 isopropanol:acetonitrile (v/v) with 10 mM ammonium formate and 0.1% formic acid (v/v). Chromatographic separation was performed at a flow rate of 0.26 mL/min using the following gradient: 32% B for 0–1.5 min, 45% B for 1.5–4 min, 52% B for 4–5 min, 58% B for 5–8 min, 66% B for 8–11 min, 70% B for 11–14 min, 75% B for 14–18 min, 97% B for 18–21 min, 97% B for 21–35 min, 32% B for 35–35.1 min, 32% B for 35.1–40 min. Mass spectrometry was performed on an Orbitrap ID-X Tribrid mass spectrometer (Thermo Fisher Scientific) with heated electrospray ionization. Each sample was injected twice for positive and negative ionization modes. MS1 and data-dependent MS2 were acquired for each injection.

### Untargeted LC/MS lipidomics analysis

Untargeted Orbitrap LC/MS lipidomics data was analyzed as previously described^54^. Lipids were first annotated by LipidSearch 4.2 (LS) (Thermo Fisher Scientific) using MS2 data, then quantified by Compound Discoverer 3.3 (CD) (Thermo Fisher Scientific) using MS1 data and LS annotations. All peak areas were normalized in CD by constant median normalization and filtered to include only peaks with LS lipid annotation names, |annotation delta mass| ≤ 5 ppm, and signal-to-noise ratio ≥ 3. All highlighted lipids in volcano plots, including all LPGs, BMPs, and PGs, were manually validated for proper CD peak integration as well as relative retention time. BMP and PG were initially annotated as PG/BMP by LS using -H MS2. BMP and PG were then further manually distinguished and annotated using relative retention time, +NH_4_ MS2, and CLN5 KO and WT standards, as previously described. All BMPs had BMP Identification Index (BMPII) (BMPII = CLN5 KO / WT) < 0.10; all PGs had BMPII > 0.70^54^.

### Clinical samples and ethical approval

The study was conducted in accordance with the Declaration of Helsinki. A subset of samples previously analyzed in Rawat et al. (2026)^47^ was used for additional analysis in the present study. All blood samples used for PBMC isolation and subsequent tagless LysoIP were collected specifically for the present study. Patients in Pisa, Italy, were enrolled through the Italian NCL Registry (ClinicalTrials.gov identifier NCT06844877) under a protocol approved by the Tuscany Regional Pediatric Ethics Committee (CEPR; approval no. 130/2024; amendment no. 198/2024). Samples from Utrecht, the Netherlands, were residual diagnostic materials stored in the Wilhelmina Children’s Hospital metabolic biobank, with consent for research use (TCBio 19–489/B; https://tcbio.umcutrecht.nl). Written informed consent was obtained from adult participants or the parents or legal guardians of participating children, with age-appropriate assent obtained where applicable.

Three female patients with late-infantile CLN7 disease were recruited in Pisa, Italy. All three carried biallelic variants in *MFSD8* (NM_152778.4; NP_689991.1). Patient 1 is homozygous for the splice-donor variant c.863+2dup, p.(Thr254Leufs*4). Plasma and dried blood spots (DBS) were collected at 6 years of age, and blood for PBMC isolation at 7.5 years. Patient 2 is homozygous for the splice-donor variant c.754+2T>A, p.?, with plasma and DBS collected at 4 years of age and blood for PBMC isolation at 5 years. Patient 3 is compound heterozygous for the missense variant c.416G>A, p.(Arg139His), and c.863+2dup, p.(Thr254Leufs*4), and plasma was collected at 12 years of age.

Plasma was analyzed from all three patients, whereas DBS and PBMCs were available only for Patients 1 and 2. PBMCs were also obtained from three unrelated healthy adult controls (M, 61y; F, 35y; M, 28y) and one unaffected heterozygous carrier parent from each of the families of Patients 1 and 2. These were the mother of Patient 1, heterozygous for c.863+2dup, and the father of Patient 2, heterozygous for c.754+2T>A. PBMC samples were collected in Pisa from freshly drawn blood, processed using the same protocol, and used for whole-cell lipid profiling and lysosomal enrichment by tagless LysoIP.

Plasma and DBS from four unrelated paediatric healthy controls (two females and two males, aged 3,8,13 and 15 years) were collected in Utrecht, the Netherlands.

### Lysosomal Isolation from Peripheral Blood Mononuclear Cells

Lysosomes were enriched from freshly isolated peripheral blood mononuclear cells (PBMCs) using the tagless LysoIP method, as previously described ^48,49^. This approach captures intact lysosomes by immunoprecipitating the endogenous lysosomal membrane protein TMEM192. PBMCs were isolated from whole blood by Ficoll-Paque density-gradient centrifugation. They were then resuspended in potassium phosphate-buffered saline (KPBS) with protease and phosphatase inhibitors, and diisopropylfluorophosphate (DIFP) to block protein degradation by elastases from residual neutrophils. A small aliquot was set aside as a whole-cell reference, and the remaining cells were homogenized with a ball-bearing cell breaker, which ruptures the plasma membrane while keeping lysosomes intact. Lysosomes were immunopurified by briefly incubating the cleared homogenate with anti-TMEM192 antibody–conjugated magnetic beads at 4 °C, followed by washes in KPBS. The whole purification took about 15 minutes. Purified lysosomes and whole-cell extracts were then processed for lipidomic analyses.

### Human PBMC Untargeted Lipidomics Data Acquisition

Untargeted LC/MS lipidomics was conducted as previously described. Liquid chromatography was performed on a Vanquish HPLC system (Thermo Fisher Scientific) with an Ascentis Express C18 column (150 × 2.1 mm; Millipore Sigma, cat. no. 53825-U) at 55 °C and 0.26 mL/min. Mobile phase A was 6:4 water:acetonitrile and mobile phase B was 9:1 isopropanol:acetonitrile (v/v), each containing 10 mM ammonium formate and 0.1% formic acid. The gradient was 32% B for 0–1.5 min, 45% B for 1.5–4 min, 52% B for 4–5 min, 58% B for 5–8 min, 66% B for 8–11 min, 70% B for 11–14 min, 75% B for 14–18 min, 97% B for 18–24 min and 32% B for 24–27 min, followed by 3 min of re-equilibration at 32% B. Samples were held at 6 °C. Mass spectrometry was performed on an Orbitrap ID-X Tribrid mass spectrometer (Thermo Fisher Scientific) with heated electrospray ionization (sheath, auxiliary and sweep gas 40, 10 and 1 arbitrary units; ion transfer tube 300 °C; vaporizer 375 °C). To increase MS2 coverage, pooled quality control (QC) samples for the whole-cell and Tagless-IP fractions were first analyzed with the AcquireX Deep Scan workflow (Thermo Fisher Scientific). Full-scan MS1 analyses of a solvent blank and of each pooled QC generated an exclusion list of background ions and an inclusion list of sample features, respectively. Each pooled QC was then injected (6 µL) iteratively with data-dependent MS2 (four times in positive and twice in negative mode) using previously described parameters. After each injection, fragmented precursors were moved from the inclusion to the exclusion list, so that each subsequent injection targeted features not yet fragmented. Each sample was then injected once in positive and once in negative ionization mode, with MS1 and data-dependent MS2 acquired for each injection (8 µL). In negative mode (spray voltage 3000 V), MS1 spectra were acquired at 120,000 resolution (m/z 250–1500; AGC target 4 × 10□; maximum injection time 100 ms; RF lens 40%; EASY-IC internal calibration). Data-dependent MS2 spectra were acquired within a 1.2 s cycle for precursors above 2.5 × 10□ intensity (1.5 m/z isolation; stepped HCD at 15, 25 and 35% NCE; 30,000 resolution; first mass m/z 75; AGC target 5 × 10 ; maximum injection time 54 ms; dynamic exclusion 2.5 s, ±10 ppm). To improve sensitivity for low-abundance lysophosphatidylglycerols (LPGs), negative-mode sample injections also used a simultaneous quantitation and discovery (SQUAD) approach, with time-scheduled targeted selected ion monitoring (tSIM) of nine LPG [M−H]⁻ ions acquired alongside data-dependent MS2 (1.5 m/z isolation; 120,000 resolution; AGC target 5 × 10 ; maximum injection time 246 ms; EASY-IC on).

### Human PBMC Untargeted Lipidomics Targeted Quantitation

Lipidomics data were analyzed in Python. Raw files were converted to centroided mzML with msconvert (ProteoWizard) using vendor peak picking, with tSIM scans retained as spectra, and processed with a custom pymzml-based workflow. Lipids were annotated by accurate mass (±5 ppm), retention time and MS2 spectra acquired in the AcquireX Deep Scan injections. Extracted ion chromatograms (±5 ppm) were generated from full-scan MS1 for all species except the LPGs, which were extracted from tSIM spectra. Peak areas were integrated within defined retention-time windows using apex-anchored boundary tracing and trapezoidal integration. All peaks were manually validated for correct peak integration and relative retention time. BMP and PG were distinguished using relative retention time and [M+NH₄]⁺ MS2. LPG, BMP, and d7-PG were all quantified from their [M−H]⁻ ions in full-scan MS1.

### Patient plasma and dried blood spot sample collection and lipid extraction

Plasma and dried blood spot (DBS) samples were obtained from patients in Utrecht, the Netherlands, and Pisa, Italy and processed as previously described^47^. Control plasma and DBS samples were obtained from the same four individuals from Utrecht, the Netherlands that served as controls in our previous study. Samples were transported to Stanford, CA on dry ice and kept at −80 °C until use. On the day of extraction, samples were thawed on ice. For plasma, 50 μL aliquots were moved to fresh tubes and combined with 1 mL of lipid extraction buffer (LEB). For DBS, dried blood spots were cut out as circular pieces with scissors, placed in fresh tubes, and combined with 1 mL of LEB. Lipids were extracted following a previously described protocol.

### Data preparation and statistics

GraphPad Prism (version 11) and matplotlib (3.11.2) were used for quantitative data presentation, and figures were assembled in Adobe Illustrator 2025. Statistical analyses were performed in Prism and in Python using SciPy (1.18.1) and statsmodels (0.15.0). Unless otherwise stated in the legends, all measurements were derived from independent samples or biological replicates.

### Data, code, and materials availability

All data are available in the main text or the supplementary materials. Plasmids and cell lines generated in this study are available from the lead contact upon request. Raw data will be deposited in a public repository and will be publicly available as of the date of publication.

## Acknowledgments

We thank all members of the Abu-Remaileh laboratory for insightful discussions and feedback. We thank Dr. Shyamal Mosalaganti, Jiameng Zong, Dr. Vikas Navratna, and Jim L. Zhang for helpful discussions about transporters, and Zhiwen (Carmen) Liao, Dr. Jan Spaas, and Dr. Miriam B. Goodman (funded by NIH: R35NS105092) for enabling the oocyte assays. We thank the Metabolomics group of the Nucleus at Sarafan ChEM-H, Stanford University, directed by Dr. Yuqin Dai, and the Neuroscience Microscopy Service, directed by Dr. Gordon Wang and managed by Dr. Marika Ruiyao Cai, for their technical support. We are also deeply grateful to the tissue donors and their families, whose generous gift made this study possible. ChatGPT (OpenAI) and Claude (Anthropic) were used to help edit the language and improve clarity. The authors reviewed and approved all content.

## Author contributions

Conceptualization: H.N.A., M.A.-R.; Methodology: H.N.A., I.B.M., A.G., M.A.-R. Investigation: H.N.A., I.B.M., A.G., I.V.P., C.R.C., M.J.M., E.S.R., D.S. Formal analysis: H.N.A., I.B.M., A.G., C.R.C., E.S.R., M.A.-R. Visualization: H.N.A., I.B.M., I.V.P., C.R.C., E.S.R., M.A.-R. Patient samples acquisition: D.S., S.D.V., S.D., M.M., F.M.S., P.M., E.S. Supervision: M.A.-R. Funding acquisition: M.A.-R. Manuscript writing-original draft: H.N.A., M.A.-R. Writing – review & editing: All authors.

